# MicroWorld: a world model for live-cell microscopy dynamics

**DOI:** 10.64898/2026.12.27.776902

**Authors:** Lyu Tang, Wenjie Sun, Yufan Wang, Xin Tang

## Abstract

Live-cell microscopy captures how individual cells move, interact and divide, yet standard analysis relies on separate, retrospective steps that report only past events. Here we introduce MicroWorld, an object-centric world model for live-cell microscopy. From each cell’s recent history, it builds a compact internal state and predicts what the cell will do next. MicroWorld unifies cell segmentation, lineage tracking and division forecasting in one framework. Averaged over eight benchmarks, it segments cells more accurately than two state-of-the-art foundation models. On five cell lines, it outperforms three cell trackers while sharply reducing false division calls, and its adapted encoder extends to 3D tracking in developing zebrafish embryos. Beyond retrospective reconstruction, MicroWorld forecasts most divisions several frames ahead from an internal state containing a biologically meaningful signal linked to early mitosis. MicroWorld helps shift live-cell microscopy from recording the past towards anticipating the future.

## Main text

Following individual living cells across multiple divisions reveals rare and heterogeneous behaviour that bulk measurements or static snapshots miss ^1^. Modern time-lapse microscopes can image thousands of cells across generations ^2^ and record whole developing embryos at terabyte scale ^3^. Automated analysis reconstructs single-cell lineages, showing that cell-cycle durations correlate across relatives (with cousins more similar than mothers and daughters) ^2^ and mapping cellular fates across intact mouse embryos ^4^. Yet such reconstruction remains strictly retrospective, reporting only what cells have already done. Even adaptive microscopes that adjust frame rate or resolution react only to the present, acting once software detects an event or its onset in the latest frames ^5–7^. Preparing for a biological transition before it begins requires software that can anticipate what each cell will do next.

Today, live-cell bioimage analysis is assembled as a chain of disconnected stages. First, segmentation outlines every cell in each frame. Networks such as U-Net ^8^ and the generalist Cellpose ^9^ segment cells and nuclei across varied imaging conditions. Foundation models adapted from Segment Anything ^10^, including µSAM^11^ and CellSAM^12^, further generalize across microscopy modalities. Next, cell trackers link outlines into trajectories by matching with gap closing and splitting (TrackMate 7^13,14^), selecting candidate outlines over time (Ultrack ^15^) or scoring links with neural networks (OrganoidTracker 2.0^16^). Related approaches learn frame-to-frame associations over short windows ^17^ or scale linking to whole embryos ^3,18^. Finally, divisions are detected either by dedicated classifiers trained to recognize mitotic stages ^19^ or as branching points in linked tracks ^14^. Because each stage builds and discards its own cell representation, errors accumulate and no stage learns to predict how each cell will evolve.

World models offer a natural way to capture this temporal evolution. Originally developed for games and simulated environments, a world model summarizes past observations in a compact internal state and predicts how that state evolves over time ^20–23^. Living cells present a similar dynamical problem. A single frame describes how a cell looks at one instant. Cues to its future behaviour lie instead in how its appearance and state have changed over recent frames. A world model for live-cell microscopy could therefore build an internal state for each cell from its recent history and predict what the cell will do next. Prior studies show that live-cell movies carry such prospective cues. Sequence-based classifiers predict which blood lineage a progenitor will adopt ^24^ and cell fate in epithelial competition ^25^. Likewise, self-supervised models that predict whether frames play forwards or backwards highlight irreversible events such as mitosis ^26^.

Adapting this world-model framework to microscopy requires choosing the right level of representation. Structured world models can decompose a dynamic scene into discrete objects and predict how each object evolves ^27^. Such models are termed object-centric because their basic unit is the individual object, here a single cell. This cell-level representation aligns directly with how biologists study living systems: experimental questions ask which specific cell divides, when it does so and what becomes of its daughters. Centring the model on each cell unites three core tasks under one representation: (i) segmentation outlines each cell, (ii) tracking preserves identity across frames and (iii) forecasting predicts future state. Yet no existing framework integrates these tasks within a single world model.

Here we introduce MicroWorld, an object-centric world model that unifies segmentation, lineage tracking and division forecasting in 2D microscopy (**Fig. 1**). Its image encoder also extends to 3D tracking. MicroWorld processes each frame with the pretrained image encoder of µSAM^11^, locates each cell and summarizes its appearance in a compact feature vector termed a cell token. The same tokens support frame-to-frame tracking and, read over each cell’s past frames, feed a temporal dynamics model that forecasts division. Averaged across eight public datasets spanning nuclei, whole cells, tissue and bacteria, MicroWorld segments cells more accurately than µSAM’s automatic instance segmentation (µSAM AIS) and CellSAM. On DynamicNuclearNet ^28^, which consists of fluorescent-nuclear movies across five cell lines, it tracks cells more accurately than Ultrack, OrganoidTracker 2.0 and TrackMate 7. On identical masks, MicroWorld makes nine false division calls where Ultrack and TrackMate 7 make hundreds. Extended to 3D, MicroWorld leads all compared cell trackers on a developing zebrafish embryo from Zebrahub ^29^ alongside strong tracking accuracy on 3D Cell Tracking Challenge benchmarks ^30,31^. Finally, MicroWorld forecasts most divisions several frames ahead from an internal state containing a biologically meaningful signal linked to early mitosis. Prospective division forecasting provides a computational basis for microscopes to prepare before a cell divides.

**Figure 1.**
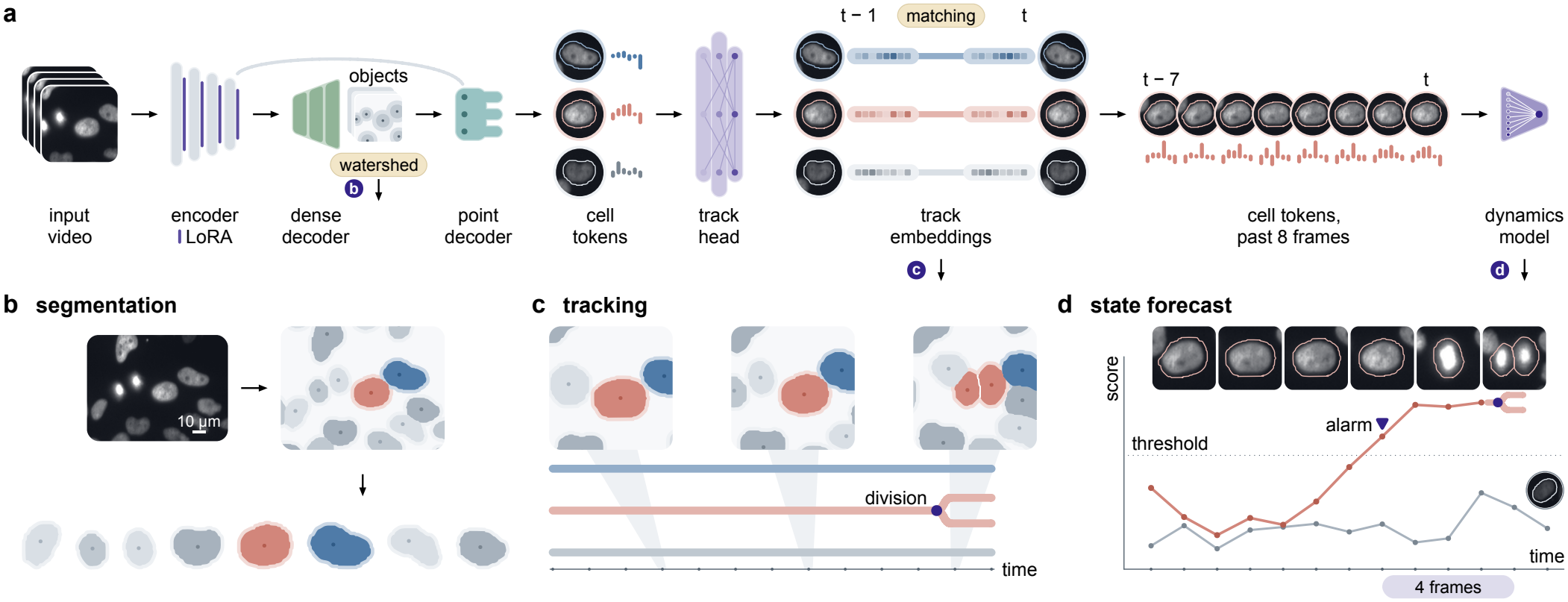
| MicroWorld is an object-centric world model unifying segmentation, tracking and division forecasting. **a**, Architecture overview on three nuclei from a DynamicNuclearNet validation movie (dividing nucleus in red, non-dividing nuclei in blue and grey). Each frame is encoded by the frozen µSAM encoder augmented with trained low-rank adapters (LoRA, indigo strips). A dense decoder predicts spatial maps from which a fixed rule extracts object points (‘objects’), and a point decoder generates one cell token per cell and frame. The track head converts cell tokens into track embeddings, and the dynamics model reads each cell’s tokens over the past 8 frames. Cream pills denote fixed rules: matching links track embeddings across frames *t −* 1 and *t*, and watershed segments the maps into at most one mask per object point retained by an objectness score. Tinted blocks indicate learned modules. Circled letters mark outputs in **b**–**d**, and the 3D pipeline is shown in **Extended Data Fig. 1b**. **b**, Predicted masks alongside the input frame and individually. **c**, Reconstructed tracks across three frames above the lineages of the three nuclei. The dot indicates a division assigned by a learned division score and fixed rules (modules not shown in **a**). **d**, State forecast showing the division forecast (probability of division within 4 frames, axis ‘score’) for the dividing red and non-dividing grey nuclei. An alarm triggers above threshold, with the pill spanning 4 frames. Scale bar, 10 µm.

### An object-centric world model for live-cell dynamics

MicroWorld takes a raw time-lapse movie and produces three outputs per cell (**Fig. 1a**). These are its per-frame outline (mask, **Fig. 1b**), its trajectory with mother–daughter branches (lineage, **Fig. 1c**) and its upcoming division probability (division forecast, **Fig. 1d**). MicroWorld operates in two stages, first encoding each detected cell as a compact cell token and then following those tokens over time.

Three modules convert each image frame into instance masks and cell tokens. First, the frozen µSAM image encoder, pretrained on diverse microscopy images, produces spatial feature maps describing local image content. Lightweight trainable layers called low-rank adapters (LoRA) ^32^ adapt these features for segmentation without altering the frozen weights. Second, a dense decoder predicts pixel-level maps of cell foreground, centres and boundaries, which locate candidate cells and later define each cell’s outline. Third, a point decoder pools each candidate’s image features into one cell token, and a confidence score (objectness) predicted from that token decides which candidates are kept (**Methods**). Representing each cell as a single token lets downstream modules follow individual cells over time.

To reconstruct trajectories, a lightweight track head maps cell tokens into track embeddings that stay similar for the same cell across frames while separating different cells. Cells in consecutive frames are linked one to one, primarily by embedding similarity (**Methods**). In parallel, a learned division score flags dividing cells, and fixed rules connect each flagged mother cell to its emerging daughter cells to form lineage trees.

A temporal dynamics model extends MicroWorld from retrospective tracking to prospective forecasting. For each tracked cell, it reads the past 8 frames of cell tokens together with displacement and area change. Single-frame appearance alone cannot capture how a cell is evolving. The model summarizes this recent trajectory into the cell’s internal state, labelled the cell latent in the figures. From this state, multi-task heads predict three future targets: upcoming division, track termination and the cell’s own future tokens. Track termination marks a track’s end, for example when a cell leaves view or can no longer be followed. Training on track termination and future tokens teaches the model how cells evolve in general, beyond the specific appearance of dividing cells (**Methods**). The division forecast is the predicted probability of division (one cell becoming two daughters) within 4 frames and raises an alarm when it crosses a fixed threshold. Unlike the retrospective division score, this forecast warns frames ahead and leaves masks and tracks unchanged.

All modules are trained sequentially and combined into one model (**Extended Data Fig. 1**). For 3D microscopy, the adapted encoder processes each depth slice and feeds a 3D detection head locating nuclear or cellular centres. Ultrack’s linking module ^15^ then connects these detections into 3D trajectories (**Methods**).

### MicroWorld segments diverse cells more accurately than two foundation models

Accurate segmentation underpins every downstream task, because a cell that is missed or merged with a neighbour cannot be reliably tracked or forecast. Following µSAM and CellSAM, we trained MicroWorld’s segmentation modules on public microscopy datasets (**Methods**). We evaluated segmentation on eight benchmarks spanning nuclei, whole cells, tissue and bacteria. These datasets were DynamicNuclearNet ^28^, the 2018 Data Science Bowl (DSB2018) ^33^, the Cell Tracking Challenge ^30,31^, Cellpose ^9^, NeurIPS CellSeg ^34^, LIVECell^35^, TissueNet ^36^ and DeepBacs ^37^. Segmentation quality was measured by mean segmentation accuracy (mSA), which ranges from 0 to 1 and averages one-to-one matching accuracy over progressively stricter outline-overlap thresholds (**Methods**). We compared MicroWorld with two state-of-the-art foundation models: µSAM AIS, which pairs the same frozen encoder with µSAM’s decoder ^11^, and CellSAM^12^.

Averaged across all eight benchmarks, MicroWorld outperforms both foundation models, reaching a mean mSA of 0.432 compared with 0.350 for µSAM AIS and 0.348 for CellSAM (**Fig. 2a**). MicroWorld leads or ties on five of the eight datasets. CellSAM leads on Cellpose, TissueNet and DeepBacs. In examples of densely packed, elongated and branched cells, MicroWorld misses or merges fewer cells than either baseline (**Fig. 2b**). Median cases across the remaining datasets appear in **Extended Data Figs. 2e and 3**.

**Figure 2.**
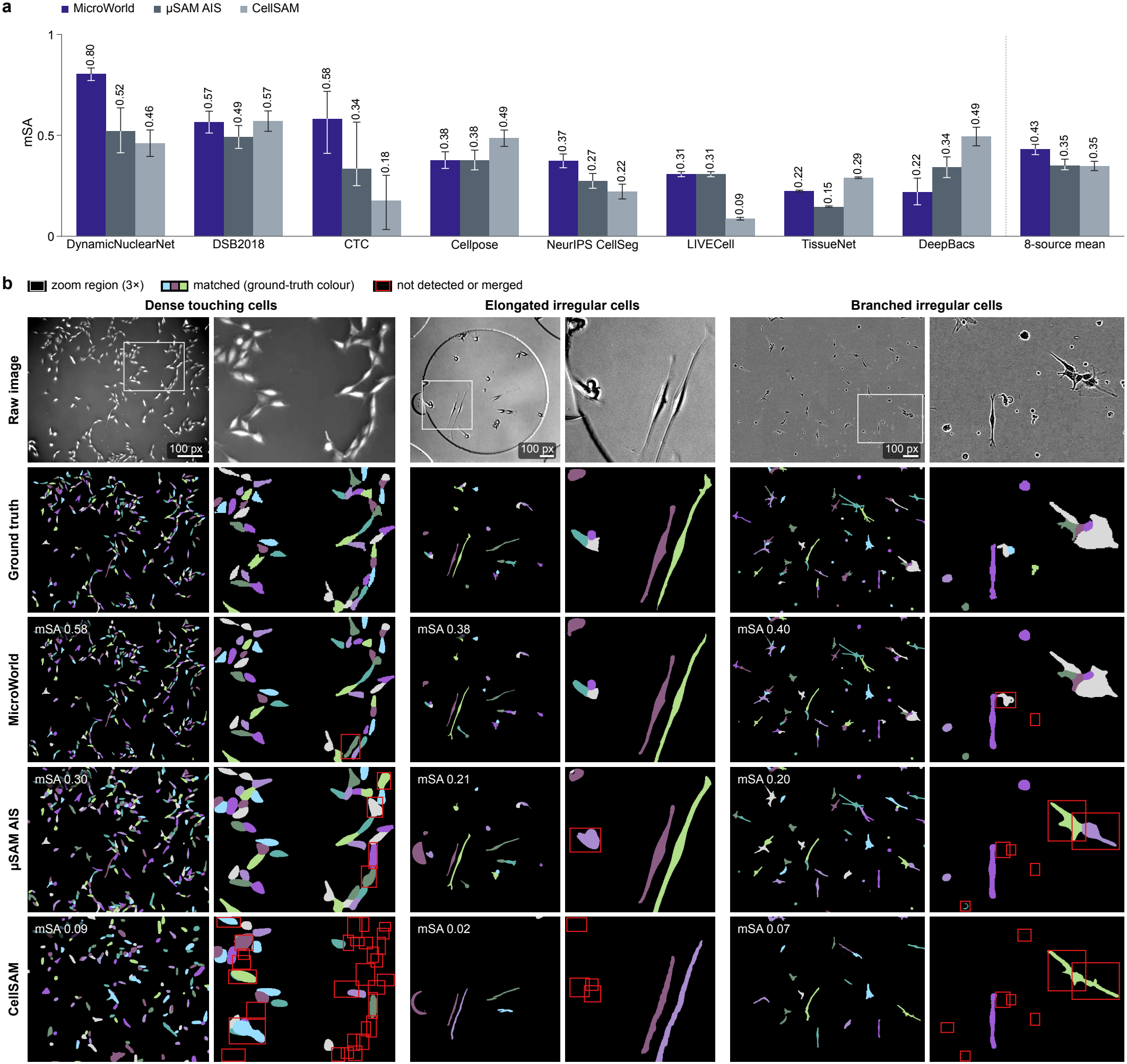
| MicroWorld segments diverse cells more accurately than two foundation models, averaged over eight datasets. **a**, Mean segmentation accuracy (mSA) of MicroWorld, µSAM AIS and CellSAM on each dataset and, right of the dashed line, the eight-dataset mean (‘8-source mean’). Bars indicate mSA (values printed above) and error bars denote 95% bootstrap CIs (**Methods**) over the 28 movies of DynamicNuclearNet’s segmentation validation split, the 8 Cell Tracking Challenge (CTC) sequences and the images of the remaining datasets. Evaluations use validation images for six datasets, official test images for DeepBacs and frames from the CTC test sequences (**Methods**). The smallest paired difference in the eight-dataset mean, against µSAM AIS, is +0.082 (95% CI 0.042–0.102). **b**, Segmentation examples across dense touching cells (CTC, PhC-C2DL-PSC), elongated irregular cells (CTC, BF-C2DL-MuSC) and branched irregular cells (NeurIPS CellSeg), selected to illustrate differences between methods (**Methods**, with DynamicNuclearNet and DeepBacs cases in **Extended Data Fig. 2e** and the remaining four datasets in **Extended Data Fig. 3**). Rows show the raw image with its zoom region (white rectangle, enlarged 3*×* at right), ground truth, MicroWorld, µSAM AIS and CellSAM on the same field. Each ground-truth cell is assigned a colour shared by any predicted mask matched at intersection-over-union (IoU) *>* 0.5, while unmatched predictions take other colours. Red boxes mark missed or merged ground-truth cells in the zoom region. Top left of each field displays full-image mSA. Scale bars, 100 pixels.

Because µSAM AIS shares the same frozen encoder, MicroWorld’s improvement comes from its trained low-rank adapters and decoders (**Extended Data Fig. 2**). On DynamicNuclearNet, this gain arises primarily from sharper nuclear contours while object detection improves only slightly (**Extended Data Fig. 2b,e**). Lightweight adaptation of a single frozen backbone therefore delivers stronger average segmentation across diverse imaging modalities.

### MicroWorld tracks cells accurately and makes far fewer false division calls

A tracking model is useful only if trajectories preserve cellular identity and lineage branches reflect true divisions. Across 12 DynamicNuclearNet test movies spanning five cell lines, MicroWorld achieved higher tracking accuracy than three established cell trackers. Controlled comparisons show that MicroWorld’s masks account for its tracking gain over Ultrack and TrackMate 7. We evaluated tracking accuracy (TRA), which ranges from 0 to 1 and penalizes the graph edits needed to convert predicted tracks into ground truth ^30,38^ (**Methods**). MicroWorld reached a mean TRA of 0.979, compared with 0.920 for TrackMate 7^13^, 0.918 for Ultrack ^15^ and 0.729 for OrganoidTracker 2.0^16^ (**Fig. 3a**, with example tracks in **Fig. 3b**). In this benchmark, Ultrack and TrackMate 7 linked masks from Cellpose-SAM ^39^ (**Methods**). When supplied with MicroWorld’s masks instead, both trackers rose to a mean TRA of 0.978 (**Extended Data Fig. 4c**). MicroWorld’s masks thus improve tracking even for other baseline models.

**Figure 3.**
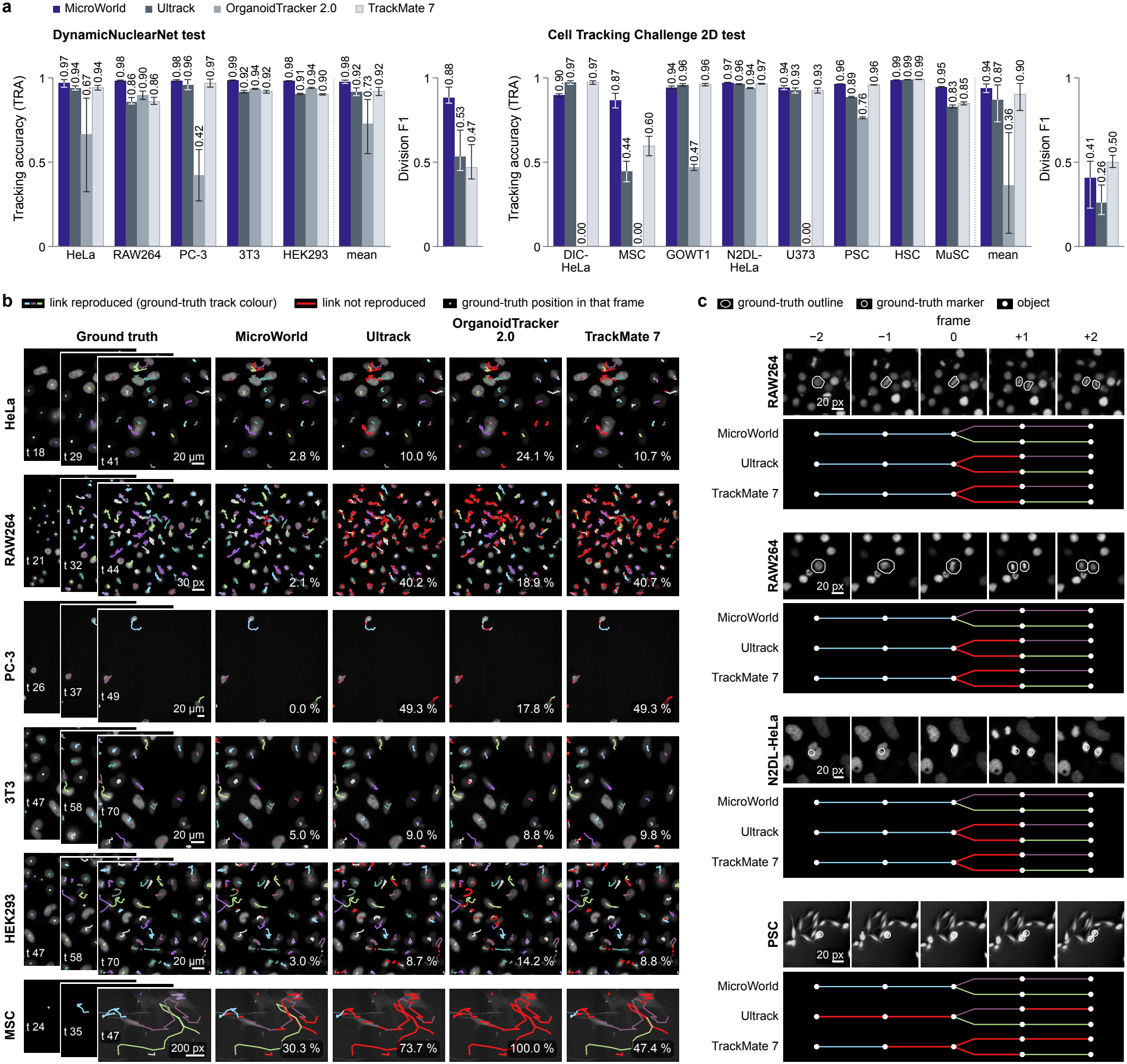
| MicroWorld outperforms three cell trackers on DynamicNuclearNet with few false division calls. **a**, Left, DynamicNuclearNet test set: tracking accuracy (TRA) per cell line (5, 3, 2, 1 and 1 movies) and across all 12 movies, alongside pooled division F1 (one-frame tolerance). Right, Cell Tracking Challenge (CTC) 2D test set: per-sequence and mean TRA across all eight sequences, alongside pooled division F1 over all eight sequences. OrganoidTracker 2.0 produced no valid output on the two longest sequences, BF-C2DL-HSC and BF-C2DL-MuSC (1,764 and 1,376 frames), and is omitted there, with its mean covering the remaining six sequences. Ultrack and TrackMate 7 link Cellpose-SAM masks for TRA and in **b**, and MicroWorld’s masks for division F1 and in **c**. OrganoidTracker 2.0 does not report 2D divisions. Whiskers denote 95% bootstrap CIs (**Methods**). Whiskers on single-movie and single-sequence bars are frame-level bootstrap intervals. Smallest paired differences between MicroWorld and a baseline on DynamicNuclearNet are +0.059 in TRA (95% CI 0.033–0.086, against TrackMate 7) and +0.351 in division F1 (0.211–0.440, against Ultrack). On the six CTC 2D sequences with OrganoidTracker 2.0 output, mean TRA is 0.931 for MicroWorld and 0.362 for OrganoidTracker 2.0, which scores zero on three of them (paired difference +0.569, 0.278–0.837). **b**, Ground-truth links over the final 24 frames, shown in track colour where reproduced and red where missed, for one DynamicNuclearNet validation movie per cell line and the CTC test sequence Fluo-C2DL-MSC. Percentages indicate the share of drawn ground-truth links not reproduced (excluding false links). **c**, Four ground-truth divisions (two in RAW264 validation movies and two in CTC test sequences) across frames *−*2 to +2 (0, mother’s last frame), paired with lineages from MicroWorld, Ultrack and TrackMate 7. Dots mark detected masks, and links are shown in track colour where reproduced and red where broken. Examples in **b** and **c** illustrate differences between methods (**Methods**, with median cases for **b** in **Extended Data** Fig. 4e). Scale bars, 20 µm or as labelled in pixels.

On DynamicNuclearNet, MicroWorld’s distinctive tracking advantage emerges in division calling. To separate lineage branching from segmentation quality, we evaluated division F1, balancing the fraction of true divisions detected with the fraction of calls correct within one frame ^30^ (**Methods**). Here, Ultrack and TrackMate 7 linked MicroWorld’s masks so all three trackers operated on identical cells. MicroWorld reached a division F1 of 0.884 versus 0.533 for Ultrack and 0.468 for TrackMate 7 (**Fig. 3a**, with example divisions in **Fig. 3c**). Because the input masks were identical, this gap arises from how each tracker calls divisions.

This margin stems from eliminating spurious splits. Across the 12 test movies, MicroWorld recalled slightly fewer ground-truth divisions than Ultrack and TrackMate 7 (145 versus 152 each). However, it cut false calls over 25-fold, making 9 compared with 244 for Ultrack and 324 for TrackMate 7 (**Extended Data Fig. 4d**). Five validation movies show the same drop (**Extended Data Fig. 5**).

MicroWorld maintained strong tracking performance across the broader imaging modalities of the 2D Cell Tracking Challenge. Over all eight 2D test sequences, MicroWorld achieved the highest mean TRA (0.940), ahead of TrackMate 7 (0.902) and Ultrack (0.871, **Fig. 3a**). On the six sequences where OrganoidTracker 2.0 produced valid output, MicroWorld clearly outperformed it (**Fig. 3a**). Together, these results show that MicroWorld’s masks drive strong tracking across methods, while its learned division score eliminates nearly all false splits on DynamicNuclearNet.

### The same encoder extends to 3D tracking in developing embryos

Because embryonic development unfolds in three dimensions, we next tested whether MicroWorld’s adapted encoder scales to volumetric 3D recordings. The same adapted 2D encoder processes each depth slice of a 3D volume. From the stacked features, a compact 3D U-Net detection head ^40^ locates the 3D centres of nuclei or cells. Ultrack’s linking module ^15^ then connects candidate objects derived from these detections across time to output 3D detections and trajectories (**Extended Data Fig. 1b** and **Methods**). **Figure 4a** displays whole-embryo detections in a Zebrahub ^29^ zebrafish recording alongside reconstructed validation tracks, and **Fig. 4b** compares example tracking links across methods.

**Figure 4.**
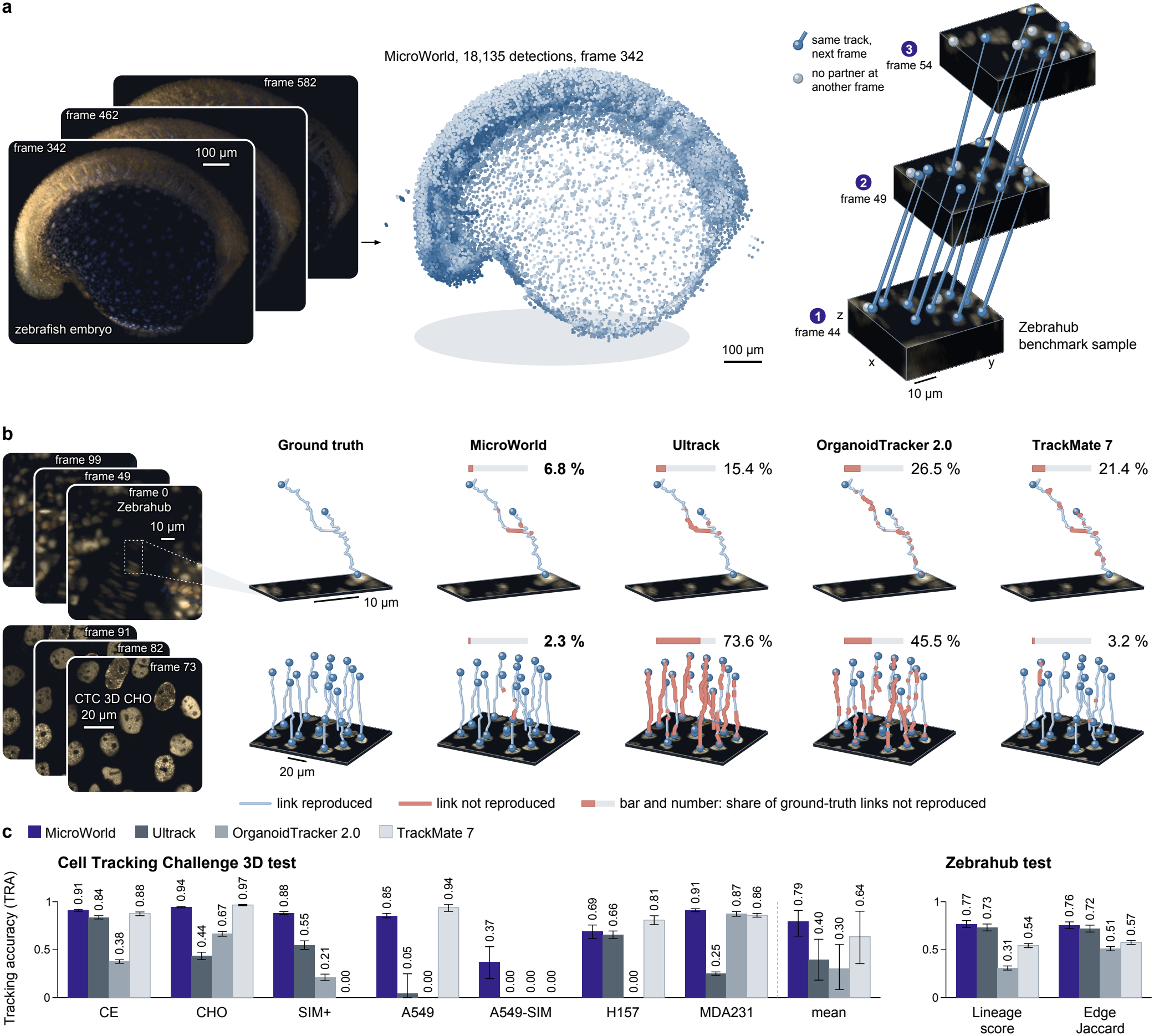
| MicroWorld extends to 3D tracking and leads the compared trackers on the Zebrahub embryo benchmark. **a**, Left, depth-coded projections of frames 342 (front), 462 and 582 from the Zebrahub zebrafish embryo recording ZSNS004. Middle, MicroWorld’s 18,135 detections in frame 342 rendered as uniform-size beads for visualization. Right, MicroWorld’s tracks in the Zebrahub validation sample from **b** at frames 44, 49 and 54: beads denote detections, blue threads connect positions of the same track 5 frames apart and grey beads mark detections without a linked partner in another displayed frame. **b**, Ground-truth links (time runs upwards) in two validation scenes, a Zebrahub lineage and a Cell Tracking Challenge segment (Fluo-N3DH-CHO), selected to illustrate differences between methods (**Methods**, with a median Zebrahub case in **Extended Data** Fig. 6c). Blue, links reproduced by each method. Red, links not reproduced. Bars and percentages report the share of ground-truth links not reproduced (excluding false links). **c**, Left, Cell Tracking Challenge (CTC) 3D test set: per-sequence and seven-sequence mean TRA. Right, Zebrahub test (one embryo): lineage score (the benchmark’s composite score, **Methods**) and edge Jaccard over 126 samples. Whiskers show 95% bootstrap CIs (**Methods**). Whiskers on single-sequence bars are frame-level bootstrap intervals. On Zebrahub, the smallest paired difference in the lineage score is +0.036 (95% CI 0.028–0.044, against Ultrack). On CTC 3D, the paired difference in mean TRA is +0.399 against Ultrack (0.204–0.593) and larger against OrganoidTracker 2.0. Scale bars, 100 µm in **a** (left, middle) and as labelled.

On the Zebrahub embryo benchmark, MicroWorld outperformed all compared trackers. The test set consists of 126 volumetric crops cut from a single developing embryo (**Methods**). This benchmark ranks methods by a composite lineage score that combines frame-to-frame link accuracy with a smaller division term (**Methods**). Specifically, it equals the adjusted edge Jaccard index plus 0.1 times the division Jaccard index. MicroWorld reached a lineage score of 0.768, ahead of Ultrack (0.732), TrackMate 7 (0.543) and OrganoidTracker 2.0 (0.309, **Fig. 4c**). Edge Jaccard, which evaluates link overlap alone, ranked all four methods in the same order. Because MicroWorld shares Ultrack’s linking module, its improvement over Ultrack comes from its 3D detections and the candidate objects and divisions constructed from them.

Ablations on the 14 Zebrahub validation samples isolate two volumetric contributions to this gain (**Extended Data Fig. 6**). Replacing slice-wise application of MicroWorld’s frozen 2D model with the 3D detection head raised node recall, the fraction of annotated nuclei matched by a detection, from 0.816 to 0.978. In addition, placing a predicted-diameter sphere wherever the 3D head detected a nucleus across successive frames outside Ultrack’s candidate segments lifted the lineage score from 0.527 to 0.641. In both cases, the gain comes from recovering nuclei that would otherwise be missed.

MicroWorld also tracked cells across seven 3D Cell Tracking Challenge test sequences. It reached the highest mean TRA (0.795), ahead of TrackMate 7 (0.635), Ultrack (0.396) and OrganoidTracker 2.0 (0.304, **Fig. 4c**). The same adapted encoder therefore extends from 2D movies to volumetric embryo recordings.

### MicroWorld forecasts cell division several frames ahead

Segmentation and tracking reconstruct what cells have already done. We next asked whether MicroWorld’s dynamics model can anticipate division before it occurs, a capability absent from the trackers above. Across 18 DynamicNuclearNet validation movies, we paired 248 dividing mothers with area-matched control nuclei from the same movie and frame that did not divide within 15 frames. Because frame intervals are unrecorded for three lines, we measure time in frames (**Methods**). In an example HeLa pair, the forecast score rose past the alarm threshold four frames before division while the matched control remained low (**Fig. 5a,b**).

**Figure 5.**
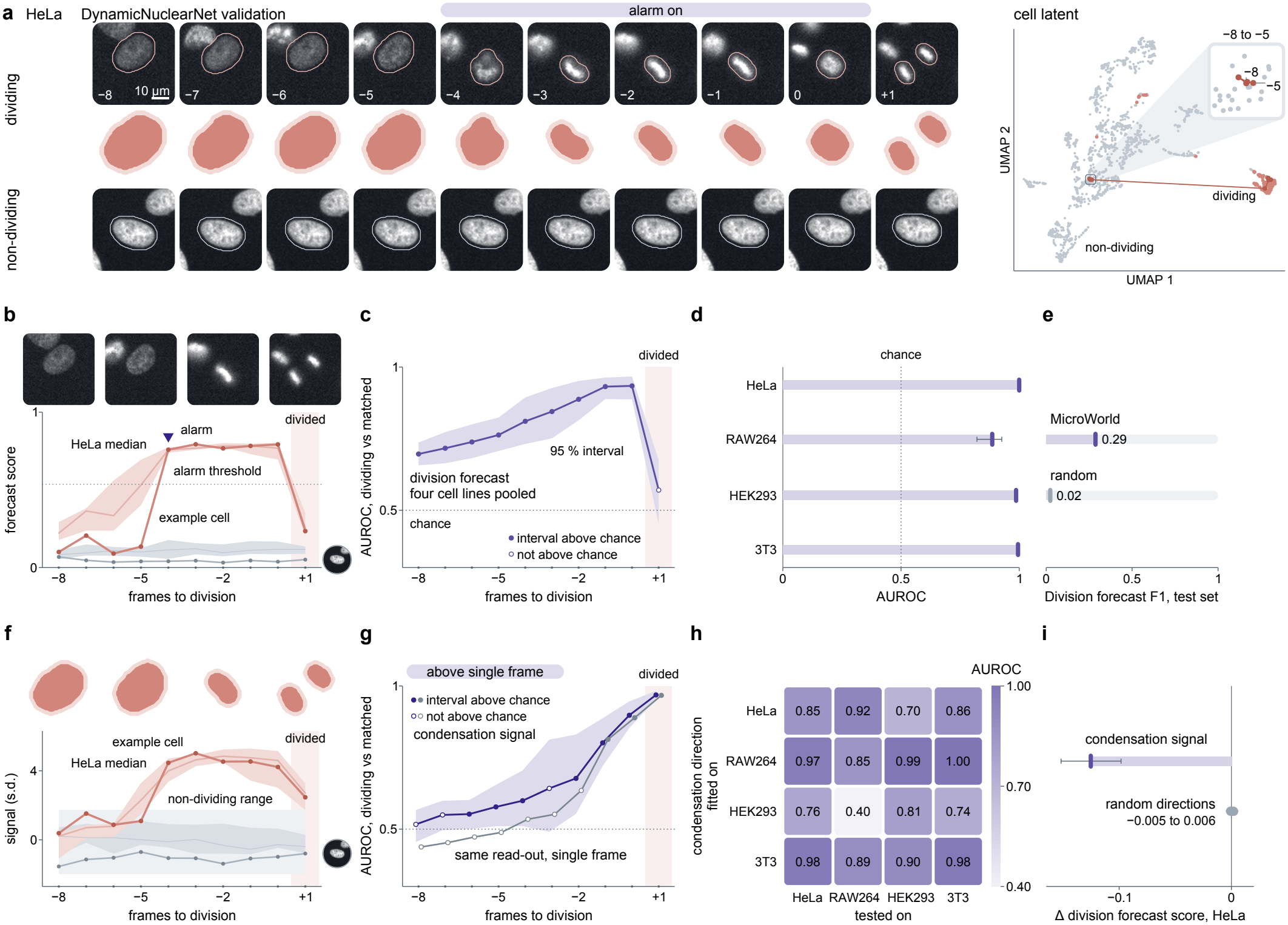
| MicroWorld forecasts cell division frames ahead from a readable internal state, and erasing a single condensation direction lowers the HeLa forecast. Except in e, data are 18 DynamicNuclearNet validation movies (248 divisions). Bands in c,g and whiskers in d,i show 95% bootstrap CIs (Methods). a, Dividing HeLa nucleus (annotated mask) and matched control (Methods), with the pill marking alarmed frames. Right, UMAP of the internal state (cell latent) highlighting dividing cells in their last 4 frames (red), with the example nucleus’s path from frame *−*8 to 0 (line) and an enlarged inset of frames *−*8 to *−*5. Scale bar, 10 µm. **b**, Division forecast for the pair (dividing red, control grey) over HeLa medians with bootstrap bands (29 divisions, 7 movies). Dotted line, alarm threshold. Triangle, first alarm. **c**, Pooled per-frame AUROC separating mothers from controls across four lines, with filled dots marking CIs above 0.5. **d**, Per-line AUROC of each nucleus’s mean forecast over frames *−*3 to 0 (range 0.886–1.000, with zero interval width for HeLa, which scored 1.000 in all resamples, and for single-movie HEK293 and 3T3). **e**, Test forecast F1 versus a random baseline. **f**, Condensation signal, the cell latent projected along the linear axis fitted to rule-based early-mitosis labels (**Methods**), plotted as in **b**. Grey band, non-dividing range. **g**, Per-frame AUROC of the condensation signal versus the single-frame read-out (same fit on the current cell token, grey), with the pill marking frames where the signal exceeds the read-out (paired 95% CI). **h**, Cross-line AUROC (signal averaged over frames *−*1 and 0) fitting on one line (rows) and testing on each line’s mothers (columns). **i**, Change in HeLa forecast score after erasing the condensation direction (90 cell-frames, 7 movies) versus 200 covariance-matched random directions (grey, 2.5th–97.5th percentiles).

Across matched pairs, MicroWorld separated dividing mothers from controls up to eight frames in advance. We quantified this separation with the area under the receiver operating characteristic curve (AUROC), where 0.5 is chance and 1.0 is perfect separation. Pooled across the four cell lines with matched pairs, AUROC climbed steadily from 0.696 at eight frames before division to 0.934 in the mother’s final frame (**Fig. 5c**). Separation persisted at every frame in between and within each cell line (**Fig. 5d** and **Extended Data Fig. 7b**).

The forecast also identified most divisions across entire movies where pre-division frames are rare. We scored every labelled cell-frame in the 18 validation movies by the area under the precision–recall curve (AUPRC), which rewards catching true divisions while keeping false alarms low. MicroWorld reached 0.411 compared with 0.017 by chance. Of 304 validation division events, 276 triggered an alarm in the 12 frames before division. The first alarm arrived a median of 5 frames ahead (**Extended Data Figs. 7c,d and 8**). A retrospective tracker, by contrast, can report a division only once the daughters have appeared.

Performance held up on the 12 test movies, where AUPRC reached 0.458 (**Extended Data Fig. 7e**). Forecast F1, balancing recall of pre-division cell-frames with alarm precision, reached 0.29 compared with 0.02 for random alarms (**Fig. 5e**). Full-movie forecasting is harder than separating balanced pairs. Every cell is scored in every frame, and only 685 of 45,371 test cell-frames are followed by division within 4 frames. Within these 2D fluorescent-nuclear movies, MicroWorld flags most upcoming divisions several frames ahead.

### Part of the forecast relies on a readable, removable internal signal

A forecast is far more trustworthy when its internal basis can be inspected and tested. We therefore searched MicroWorld’s internal state for a readable signal linked to early mitosis. We examined DynamicNuclearNet training nuclei one to three frames before division. Rules combining division timing, brightness and area labelled a subset as early mitotic (prometaphase or metaphase) and the rest as interphase (**Extended Data Fig. 9a**). We fitted a single linear direction in the internal state separating these two groups ^41^ (**Methods**). Because chromosomes condense at mitotic entry ^42^, we call each cell’s projection along this axis, from interphase towards early mitosis, its condensation signal.

This linear signal separated dividing mothers from matched controls most sharply starting two frames before division. Over those frames, AUROC rose from 0.677 to 0.898 in the mother’s final frame (**Fig. 5f,g**). A direction fitted on one cell line also generalized across others, achieving an AUROC of 0.70 or higher in 11 of 12 cross-line pairs (**Fig. 5h**).

Removing this direction selectively weakened the forecast. Using least-squares concept erasure (LEACE) ^43^, we shifted each cell’s internal state until its condensation signal matched the training mean and recomputed the predicted division probability. On HeLa nuclei labelled as early mitotic one to three frames before division, erasure lowered the mean forecast score by 17%, from 0.738 to 0.613 (*−*0.125). Erasing random directions drawn from the same state covariance shifted the score by under 1% (2.5th–97.5th percentiles, *−*0.005 to 0.006, **Fig. 5i**). Pooled across all 232 early-mitotic cell-frames in 16 validation movies, erasure cut the mean score by 14%, from 0.717 to 0.620 (*−*0.097, **Extended Data Fig. 9e**). Part of MicroWorld’s forecast therefore relies on a single linear direction in its internal state that can be read and erased.

### Cell history, visual appearance and dynamics learning drive forecasting

To test which design choices drive forecasting, we varied one factor at a time and retrained each ablated model across three seeds (**Extended Data Fig. 10** and **Methods**). The full architecture achieved a three-seed mean validation AUPRC of 0.405 (the final model reaches 0.411). Temporal history proved essential. Restricting input from 8 frames to one frame dropped AUPRC sharply to 0.145 (**Extended Data Fig. 10c**). Forecasting therefore depends on how a cell’s state changes over recent frames.

Visual appearance carried far more predictive information than track geometry. Models trained on cell tokens alone reached an AUPRC of 0.372, whereas models given only spatial movement and area changes fell to 0.097 (**Extended Data Fig. 10d**). Multi-target dynamics learning also mattered: training solely to predict division, without predicting track termination and future cell tokens, lowered AUPRC to 0.270 (**Extended Data Fig. 10e**). Learning general cell dynamics therefore improves prediction of a specific biological event.

Finally, encoder adaptation substantially strengthened the retrospective division score used to assemble lineages (**Methods**). A division branch with lightweight encoder adapters reached a division F1 of 0.856 across the 18 validation movies, compared with 0.775 on frozen features alone (**Extended Data Fig. 10b**). Together, these ablations show how each tested component contributes: temporal history, segmentation-derived appearance tokens and general dynamics supervision power prospective forecasting, while dedicated encoder adaptation sharpens retrospective lineage calling.

## Discussion

MicroWorld is an object-centric world model for live-cell microscopy that unites cell segmentation, lineage reconstruction and division forecasting in 2D and extends its adapted encoder to 3D tracking. By summarizing each cell in every 2D frame as a shared cell token, the model learns a compact internal state from each cell’s recent trajectory. This design achieves strong retrospective accuracy while enabling forecasting several frames before division. Our findings also show that visual tokens learned solely for segmentation already encode cues to upcoming division, demonstrated here on fluorescent nuclei across five cell lines.

Tracing each performance gain to its underlying component clarifies why MicroWorld’s modular architecture works well in practice. Segmentation improvements over µSAM AIS stem from the low-rank adapters and decoders added to the frozen encoder. On DynamicNuclearNet, these modules primarily sharpen nuclear boundaries. MicroWorld’s masks also explain its tracking advantage over Ultrack and TrackMate 7 on DynamicNuclearNet, while its learned division score drives the more than 25-fold drop in false division calls. When supplied with these masks, both trackers matched MicroWorld’s tracking accuracy (**Extended Data Fig. 4c**). On the 2D Cell Tracking Challenge, TrackMate 7 linking these masks reached a higher division F1 than MicroWorld (0.499 versus 0.407, **Fig. 3a**). Segmentation therefore already carries much of the information that tracking requires. We trained the track head and dynamics model sequentially on frozen cell tokens so that tracking or forecasting objectives cannot degrade generalist segmentation across modalities. Separately, lightweight adapters in the division branch sharpen division calls without altering the shared encoder. Using predicted states to guide tracking is a natural next step.

MicroWorld builds a live-cell world model directly on established community bioimage tools. Specifically, it adapts µSAM^11^ much as µSAM adapted Segment Anything ^10^, and pairs learned cell tokens with Hungarian assignment ^44^ in 2D and Ultrack’s linking module ^15^ in 3D. Building on this foundation, MicroWorld elevates retrospective bioimage analysis into a unified world model that tracks each cell’s internal state and forecasts its evolution. Whereas earlier work anticipated cellular fates with dedicated classifiers trained for individual questions ^24,25^, MicroWorld forecasts division directly from shared segmentation tokens followed along each lineage. Within a recent functional taxonomy dividing world models into renderers (generating pixels), simulators (evolving state) and planners (selecting actions) ^23^, MicroWorld functions as a simulator. Unlike action-planning world models developed for games or simulated environments ^21,22^, it observes without intervening and leaves masks and tracks unchanged. This observational scope reflects current training data: public live-cell datasets provide lineage annotations without labelled interventions.

Three limitations of the current framework point to clear priorities for future work. In 3D, persistent cell tokens, volumetric instance masks and division forecasting should be developed natively, extending the current pipeline of 3D detection and Ultrack linking. In addition, the biological identity of the condensation signal remains to be established. Because its training labels derive from rule-based criteria, a fitted linear direction reflects only distinctions encoded in those rules ^41,45^. Benchmarking against expert mitotic-phase annotations, dedicated phase classifiers ^19^ and fluorescent cell-cycle reporters ^46^ will clarify what this condensation axis represents and when the forecast rises relative to visible mitotic onset. Finally, division forecasting was evaluated in frames on 2D fluorescent-nuclear movies from one dataset and should next be validated on independent datasets with calibrated timestamps and annotated divisions.

Looking ahead, bringing world models to live-cell microscopy opens three experimental directions and a clear path for future modelling. First, multi-frame forecasts could enable adaptive microscopes ^5–7^ to initiate high-resolution imaging or targeted optical perturbation before a cell divides. Second, showing that part of a forecast’s internal basis can be read and selectively erased supports inspectable, testable models of cellular state dynamics. Third, following a persistent visual representation along each lineage could extend this framework to cell death, differentiation, migration shifts and drug response. On the modelling side, MicroWorld shows that upcoming division can be forecast from an internal state learned solely from observational movies. As time-lapse datasets with defined drug, genetic or optical perturbations become available, this cell-centred framework can condition predictions on each intervention. Comparing alternative futures of the same cell would enable counterfactual inference and extend the simulator into a planner capable of proposing and guiding closed-loop experiments. By uniting segmentation, tracking and forecasting around individual cells, MicroWorld lays a foundation for predictive live-cell microscopy.

## Methods

### Overview

MicroWorld is an object-centric world model for live-cell microscopy that unifies cell segmentation, lineage tracking and prospective division forecasting in 2D. Its adapted encoder also extends to 3D tracking (**Fig. 1** and **Extended Data Fig. 1**). Built on the frozen image encoder of µSAM, MicroWorld represents each segmented cell in every 2D frame as a compact cell token. These tokens filter candidate detections, link cells across consecutive frames and, over an 8-frame history, forecast upcoming division. In 3D, the same adapted encoder feeds a compact 3D detection head whose detected nuclei or cells are linked into volumetric tracks. Modules were trained sequentially, segmentation first and then the track head and dynamics model on fixed tokens, and combined into one eight-component model (**Extended Data Fig. 1c**).

### Datasets and splits

We used public microscopy datasets for three tasks: 2D cell segmentation, 2D tracking with division forecasting and 3D tracking. For 2D segmentation, the model was trained on the training splits of eight public datasets. These are DynamicNuclearNet ^28^, the 2D Cell Tracking Challenge ^30,31^, Cellpose ^9^, the NeurIPS cell segmentation challenge ^34^, DSB2018^33^, LIVECell^35^, TissueNet ^36^ and DeepBacs ^37^. Segmentation evaluation used validation splits for six datasets, the official DeepBacs test set and 3,871 frames of 2D Cell Tracking Challenge ‘02’ sequences with silver-truth masks (**Extended Data Fig. 2a**). Silver-truth masks are computed by the challenge as the majority opinion of several submitted algorithms. The six validation splits used fixed partitions held out from training for DSB2018 and Cellpose, and the nuclear image channel with whole-cell annotations for TissueNet. For DynamicNuclearNet, segmentation evaluation used a separate split of 1,417 images across 28 movies including a sixth line, RPE (**Extended Data Fig. 2d**).

For 2D tracking and division forecasting, we used DynamicNuclearNet ^28^ and ten 2D datasets from the Cell Tracking Challenge ^30,31^. Eight datasets served for evaluation (DIC-C2DH-HeLa, Fluo-C2DL-MSC, Fluo-N2DH-GOWT1, Fluo-N2DL-HeLa, PhC-C2DH-U373, PhC-C2DL-PSC, BF-C2DL-HSC and BF-C2DL-MuSC), with Fluo-C2DL-Huh7 and the simulated Fluo-N2DH-SIM+ added for training. DynamicNuclearNet comprises fluorescent-nuclear movies from five cell lines (HeLa, RAW264, PC-3, 3T3 and HEK293), partitioned into 91 training, 27 validation and 12 test movies. Validation analyses in **Fig. 5** and **Extended Data Figs. 7–9 and 10b–e** use 18 validation movies, and test evaluations use the 12 test movies. Because frame intervals are unrecorded for three lines, forecast horizons and alarm lead times are reported in frames. On the 2D Cell Tracking Challenge, ‘01’ sequences served for training and validation and ‘02’ for testing.

For 3D tracking, we used seven 3D datasets from the Cell Tracking Challenge ^30,31^: Fluo-N3DH-CE, Fluo-N3DH-CHO, Fluo-C3DH-A549, Fluo-C3DH-H157, Fluo-C3DL-MDA231 and the simulated Fluo-N3DH-SIM+ and Fluo-C3DH-A549-SIM. Again, ‘01’ sequences served for training (CE, CHO, SIM+ and MDA231) and validation, and ‘02’ sequences for testing. We also used Zebrahub ^29^ crops from the Kaggle competition ‘Biohub - Cell Tracking During Development’, which provides 100-frame 3D crops with sparse lineage ground truth. We excluded 4 crops identical to public test examples, leaving 195 of the competition’s 199 training crops. Of these, 69 crops come from one embryo (55 training, 14 validation), while 126 crops from a second embryo form the test set.

### Segmentation model

The segmentation part finds the cells in each frame, describes each one by a cell token and draws its outline. Input frames are converted to single-channel greyscale and normalized by their 1st and 99th percentiles. Cellpose images and RGB DeepBacs images are exceptions, keeping three channels scaled to [0, 1]. All frames are resized to 1,024 *×* 1,024 pixels. Feature extraction uses the frozen ViT-B vision transformer ^47^ from µSAM’s light-microscopy model ^10,11^. Low-rank adapters ^32^ (rank 64 on attention projections and rank 128 on feed-forward layers) were trained jointly with an initial dense decoder across the eight segmentation datasets. Each adapted weight matrix of the encoder becomes

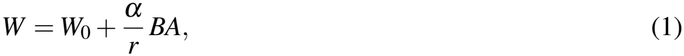

where *W*_0_ is the frozen weight of an attention projection or feed-forward layer, *A* and *B* are trained matrices with *r* rows and *r* columns, respectively, *r* is the rank, *B* is initialized to zero and *α* = 2*r*. The final dense decoder is a convolutional network trained on the same datasets with the encoder and adapters frozen. It combines encoder features with a three-convolution stem applied to the input frame to predict foreground, centre and boundary maps, from which a fixed rule extracts candidate object points.

The point decoder is a 6-layer, 8-head transformer ^48^ of width 256 trained with the encoder, adapters and initial dense decoder frozen. Each query token starts at its candidate object point and attends to encoder features inside its coarse mask and to all other tokens in the frame. This yields one cell token per candidate cell and frame. In each layer and head, the cross-attention of query token *i* to encoder features yields

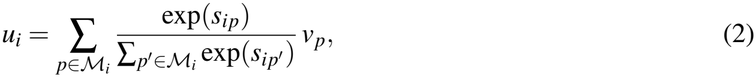

where the coarse mask *M_i_* holds the positions *p* whose mask logit, predicted from the token at the layer input, is non-negative (all positions if empty), *s_ip_* is the scaled query-key dot product and *v_p_* is the value at *p*. An objectness score predicted from each token retains or discards candidate points. A watershed ^49^ seeded at retained points on the foreground and boundary maps then yields at most one mask per point. Tokens thus select objects while watershed defines contours.

### Tracking and division calling in 2D

The track head provides the embeddings that link each cell from frame to frame. It is a 3-layer, 8-head spatiotemporal transformer that converts cell tokens into track embeddings. We trained it with a contrastive tracking loss and a division head on clips from DynamicNuclearNet training movies and 2D Cell Tracking Challenge ‘01’ sequences. During training, the encoder, adapters and point decoder stayed frozen, except for the linear projection passing cell tokens to the track head. For one clip, the contrastive tracking loss is

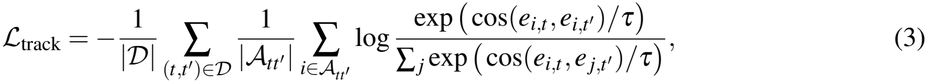

where *A_tt′_* holds the cells present in both frames except mothers whose last frame lies in the clip and whose frame *t* is among their last 4 frames, and *j* runs over the cells of frame *t^′^*. Here *e_i,t_* is the track embedding of annotated cell *i* in frame *t*, and *D* holds all ordered consecutive-frame pairs (in both directions) with non-empty *A_tt′_*. Cosine similarity is denoted cos and the temperature *τ* is 0.1. Cells are linked across consecutive frames by Hungarian assignment ^44^ on the cosine distance between track embeddings with a small spatial term, refined by fixed threshold and lineage rules. The cost of linking cell *i* in frame *t −* 1 to cell *j* in frame *t* is

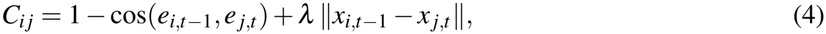

where *x_i,t_* is the object point of cell *i* in frame *t*, in pixels of the 1,024 *×* 1,024 grid, and *λ* = 0.02 per pixel. A learned division score comes either from a division branch with its own low-rank adapters or from the track head. It triggers fixed rules that pair dividing mothers with newly appearing daughter tracks and prune spurious splits. This retrospective score builds lineages once daughters appear, whereas the division forecast (below) predicts divisions frames earlier and leaves tracks unchanged.

### The 3D tracking pipeline

In 3D, MicroWorld detects nuclei or cells and links them over time with Ultrack’s linking module. For 3D data, the frozen encoder with its 2D adapters encodes each *z* slice independently, and feature maps are stacked along *z*. A single compact 3D U-Net detection head ^40^ is shared across all 3D datasets. It predicts a centre heat map, sub-voxel centre offsets and log diameters of nuclei or cells. It was trained on the 55 Zebrahub training crops and 3D Cell Tracking Challenge ‘01’ frames. Candidate objects combine Ultrack ^15^ segment blocks (its candidate segments) containing a detection with predicted-diameter spheres at recurring detections outside all blocks. Alternatively, detection-centred objects are paired with unmatched slice-merged masks from the frozen 2D model. Ultrack 0.8.0 links these candidates via overlap edges and an integer linear program, while a learned 3D division discriminator proposes division candidates to the solver. The 3D pipeline produces detections and links, which constitute the evaluated 3D predictions. **Figure 4a** shows whole-embryo detections on a public Zebrahub recording.

### Dynamics model and division forecast

The dynamics model builds an internal state for each tracked cell from its recent history and predicts the cell’s future from this state. It is a 4-layer, 4-head temporal transformer of width 256 in which each frame attends only to itself and earlier frames. At frame *t*, it reads a single tracked cell’s token history from frames *t −* 7 through *t*. Each frame token is concatenated with spatial displacement, log area ratio relative to frame *t* and a missing-frame indicator. The transformer’s normalized output at frame *t* defines the cell latent, the model’s internal state of the cell at that frame, with no information exchanged across different cells. The map of cell latents in **Fig. 5a** uses uniform manifold approximation and projection (UMAP) ^50^. Multi-task heads predict probabilities of division and track termination (the end of the cell’s track, including at division) within 1, 2, 4, 8 and 12 frames. Additional heads regress the cell’s own future token 1, 2, 4 and 8 frames ahead and predict that regression error. For cell *i* at frame *t*, the cell latent and the division probabilities are

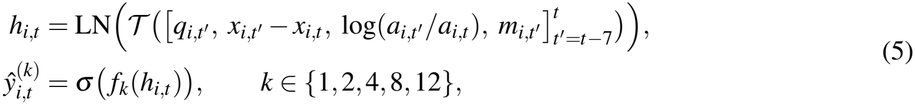

where *q_i,t′_*, *x_i,t′_* and *a_i,t′_* are the cell token, object point and mask area of cell *i* in frame *t^′^*, and *m_i,t′_* is 1 if the cell is present and 0 for a missing frame, which is excluded from attention. Here *T* is the temporal transformer read out at frame *t*, LN is layer normalization and *f_k_* is the division head’s output for horizon *k*. The logistic function is *σ*, and 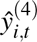 is the division forecast. Each training example comprises one cell at one frame with its 8-frame history. We trained the model on 932,462 DynamicNuclearNet training samples (451,997 from ground-truth tracks and 480,465 from tracker-generated tracks). Training used AdamW ^51^ (learning rate 10*^−^*^3^, batch size 1,024) with multi-task losses balanced by learned task-uncertainty weights ^52^. The training loss is

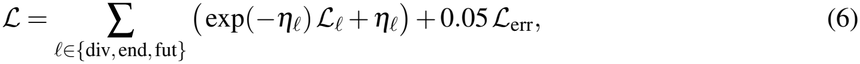

where *η_ℓ_* are learned log-variances, and *L*_div_ and *L*_end_ are focal losses with up-weighted positives for division and track termination, averaged over all labelled cell-frames and horizons. The future-token loss *L*_fut_ is the smooth *L*_1_ error of predicted future tokens divided by that of copying the current token. It is computed where the future token is observed and averaged over all four horizons. The auxiliary loss *L*_err_ is the smooth *L*_1_ loss between the auxiliary head’s output and the logarithm of the regression error.

The division forecast is the head’s predicted probability (in [0, 1]) of division within 4 frames, computed after tracking for every tracked cell and frame. An alarm triggers when this score reaches 0.536, the 95th percentile of the score in cell-frames not followed by division within 4 frames.

### Condensation signal and linear concept erasure

To inspect what the forecast relies on, we fitted one linear direction in the internal state (cell latent) separating early-mitotic from interphase nuclei. We then measured each cell’s projection along this direction and selectively removed it. Weak mitotic labels on training nuclei came from rules combining division timing with each annotated mask’s brightness and area relative to earlier frames. These rules classified nuclei as prometaphase/metaphase or interphase. On dividing training nuclei 1–3 frames before division, we fitted the linear probe direction *w* = Σ*^−^*^1^*c*. Here *c* is the covariance between the cell latent and the weak label, and Σ is the ridge-regularized latent covariance, both centred within each pre-division frame offset. Projecting the cell latent onto *w* and standardizing against the 435,863 interphase training cell-frames yields the condensation signal. For cell *i* at frame *t*, this signal is

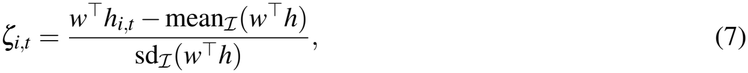

where *h_i,t_* is the cell latent of equation (5) and the mean and standard deviation are taken over the set *I* of interphase training cell-frames. The non-dividing range in **Fig. 5f** spans the 2.5th–97.5th percentiles of this signal in the 29 HeLa matched controls over frames *−*8 to 0. Applying the same fit to the current cell token yields the single-frame read-out ^41^. Applying it to the 8-frame mean token or four annotated-mask features (area, mean intensity, eccentricity and solidity) yields the comparison read-outs in **Extended Data Fig. 7a**. For cross-line generalization, *w* was fitted on each line’s training labels and evaluated on every line’s validation divisions (excluding PC-3, with 3 labelled training cell-frames).

Linear concept erasure used a rank-one LEACE edit ^43^, shifting each cell latent along *c* until its projection along *w* equalled the training mean. The edited cell latent is

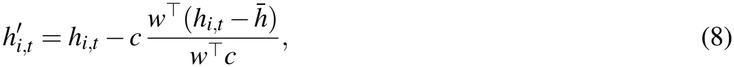

where *h̅* is the mean cell latent of the cell-frames used to fit *w*, so that 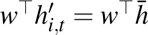. The forecast was then re-evaluated on prometaphase/metaphase-labelled validation cell-frames 1–3 frames before division, in HeLa and pooled across lines (**Extended Data Fig. 9e**). Controls repeated this edit along 200 covariance-matched random directions, each with *c* drawn from a normal distribution of covariance Σ. Another control set coordinates within a four-dimensional cell-line read-out subspace to their means. This subspace is spanned by the four leading singular vectors of the weights of a linear cell-line classifier fitted on training cell latents.

### Evaluation metrics

These measures score how well cells are outlined, tracked and forecast. Because metrics with similar names differ between studies ^53^, we define each measure here. Per-image segmentation accuracy at an intersection-over-union (IoU) threshold is TP*/*(TP + FP + FN) over one-to-one Hungarian matches. Here TP counts matched pairs above the threshold, while FP and FN count unmatched predictions and missed annotations. Mean segmentation accuracy (mSA) averages this score across IoU thresholds from 0.50 to 0.95 in steps of 0.05. Scores are then averaged across images on the 1,024 *×* 1,024 grid, capped at 300 annotated instances per image (2,000 for NeurIPS CellSeg). Tracking accuracy (TRA) and detection accuracy (DET) follow Cell Tracking Challenge graph-based definitions ^30,38^, and division F1 is the pooled F1 score of branching correctness with a one-frame tolerance, BC(1) ^30^. On Zebrahub, predicted and annotated nuclei are matched one to one within each frame, up to a centroid distance of 7 µm. Predicted tracks are scored by the edge Jaccard index and the lineage score. The lineage score equals the adjusted edge Jaccard index plus 0.1 times the division Jaccard index. The unadjusted edge Jaccard index is TP*/*(TP + FP + FN) over frame-to-frame links, with counts summed across samples. Here TP counts reproduced annotated links and FN counts missed annotated links. FP counts any other predicted link leaving a matched nucleus with an annotated outgoing link or entering one with an annotated incoming link. Because annotations are sparse, all other predicted links are ignored. To account for detection count, the benchmark rescales each sample’s edge Jaccard index *J* to max(0*, J* (1 *−* 0.1 (*N*_pred_ *− N*_true_)*/N*_true_)). Here *N*_pred_ is the predicted detection count in the sample and *N*_true_ is the benchmark’s estimated true count. This adjusted index decreases with excess detections, increases with fewer, and is averaged across samples with weights TP + FP + FN. The division Jaccard index is TP*/*(TP + FP + FN) over divisions with a one-frame tolerance and counts summed across samples. Node recall is the share of annotated nuclei matched within 7 µm, averaged across samples.

For division forecasting at horizon *k*, division is dated to the mother’s final frame. A cell-frame is positive if division occurs within 1–*k* frames, negative if none occurs within *k* frames over a fully observed horizon, and unlabelled otherwise. Forecasts were scored on MicroWorld’s own detections and tracks. Detections were matched one to one to the nearest annotated cells within a fixed distance, with division times taken from annotated lineages. AUPRC is computed as average precision over all labelled cell-frames, with chance equal to the fraction of positive cell-frames. Per-frame AUROC runs from frame *−*8 to +1 relative to division (0 denotes the mother’s final frame and +1 the mean across both daughters). It compares dividing mothers against matched controls from the same movie and frame. Each control is the interphase-labelled nucleus (weak labels above) with no division within 15 frames that lies closest to the mother’s baseline area (its median 8–12 frames before division). A division event counts as alarmed if the mother crosses the threshold during the 12 frames before division, with lead time measured from the first alarmed frame. Division events are divisions with at least one scored mother cell-frame in these 12 frames. The 248 matched-control divisions and 304 total division events represent two selections from the same 18 validation movies (PC-3 contributes none of the matched pairs). Forecast F1 compares alarmed cell-frames against cell-frames followed by division within 4 frames across the 12 test movies, versus the expected F1 of equally many random alarms.

### Baseline methods

All baselines were run from their official releases using published weights where applicable. Segmentation baselines were µSAM AIS^11^ (µSAM’s automatic instance segmentation decoder on the same frozen encoder without adapters) and CellSAM^12^ (official weights, version 1.2, default arguments). All models were evaluated on the identical 1,024 *×* 1,024 grid. Tracking baselines comprised Ultrack 0.8.0, TrackMate 7^13^ (version 7.14.0) and OrganoidTracker 2.0^16^ using its published weights. In 2D, Ultrack and TrackMate 7 linked identical masks: Cellpose-SAM^39^ (version 4.2.1.1) masks for TRA and MicroWorld’s masks for division F1. TrackMate 7 used default linking costs, splitting enabled, one-frame gap closing, merging disabled and its label-image detector in 2D. In 3D, each used its native detector. OrganoidTracker 2.0 entered no division F1 comparison, as it reports no 2D divisions.

### Ablations

Ablations change one part of the model at a time to measure what that part contributes. In **Extended Data Fig. 10**, the adapter-equipped division branch is compared against the track head’s native score and against the branch’s head trained on frozen cell tokens without adapters. Each ablated dynamics model alters one factor relative to the full recipe. It is trained for 3,000 steps across random seeds 0, 1 and 2 and evaluated by validation forecast AUPRC. The reference three-seed mean is 0.405, and the final model reaches 0.411.

### Statistics and reproducibility

Confidence intervals (CIs) are 95% percentile bootstrap ^54^ intervals computed with 10,000 resamples (1,000 in **Extended Data Fig. 6**) using fixed random seeds. The resampling unit is the movie on DynamicNuclearNet, the sequence on the Cell Tracking Challenge and the image on the remaining segmentation datasets. On Zebrahub, we resampled crop samples and recomputed the benchmark’s aggregation per resample. **Extended Data Fig. 6b** instead resamples the 8 spatiotemporally overlapping sample groups. Unit counts comprise 12 test movies and 6 or 8 ‘02’ sequences in 2D tracking (depending on the comparison), and 7 ‘02’ sequences and 126 Zebrahub test samples in 3D. Forecast and latent read-out analyses share identical bootstrap draws across the 18 validation movies, and within-movie frame-level intervals are never used to compare methods. Method differences are paired within each bootstrap resample. The legends of **Figs. 2 to 4** highlight paired differences whose 95% CI lies above zero. For each comparison, we report the smallest gain over a baseline and its 95% CI without multiple-comparison adjustment. Displayed examples in **Figs. 2b, 3b,c and 4b** were selected to illustrate differences between methods, and the pair in **Fig. 5a,b** to illustrate forecasting. Median cases appear in **Extended Data Fig. 4e** and **Extended Data Fig. 6c** (Zebrahub). **Extended Data Fig. 2e** shows the candidate image nearest each group’s median difference. For **Extended Data Fig. 3**, we filtered candidate images with 5–299 annotated objects to the 10% nearest each dataset’s median mSA difference between MicroWorld and µSAM AIS. From these, we displayed the two images nearest MicroWorld’s median mSA, each cropped to a square window holding the lower median of annotated object counts across window positions. **Extended Data Fig. 5** analyses the same five validation movies shown in **Extended Data Fig. 4e**. For **Extended Data Fig. 8**, eligible alarmed divisions in each cell line required a matched control, a mother tracked from frame *−*8 and crop windows lying fully inside the image. We then selected the three events nearest each line’s median first-alarm lead time, breaking ties by distance to the line’s median forecast trace. The dynamics model was trained with PyTorch ^55^ 2.11.0, ROC and precision–recall areas were computed with scikit-learn ^56^ and Cell Tracking Challenge metrics ^31,38^ with py-ctcmetrics ^57^. Runtimes were 35.4 s per validation movie (median) for the 2D pipeline (NVIDIA H200 NVL) and 13.1 s per frame (mean) for 3D detection (NVIDIA GB10).

## Data availability

All datasets analysed in this study are publicly available: DynamicNuclearNet ^28^, the Cell Tracking Challenge ^30,31^, Zebrahub ^29^, Cellpose ^9^, the NeurIPS cell segmentation challenge ^34^, DSB2018^33^, LIVECell^35^, TissueNet ^36^ and DeepBacs ^37^. The Zebrahub tracking benchmark is hosted at https://www.kaggle.com/competitions/biohub-cell-tracking-during-development. No new imaging data were generated.

## Code availability

Source code, training scripts, evaluation pipelines and pretrained weights for MicroWorld are available to editors and referees during review and will be released in a public repository upon publication.

## Acknowledgements

We thank Tim Cao and Ruifei He for reviewing the manuscript and providing helpful feedback. We thank the researchers who made their imaging datasets and cell lineage annotations publicly available. L.T. was supported by Genome British Columbia’s Genomics Innovation Fund (GIF010). X.T. acknowledges support from the Natural Sciences and Engineering Research Council of Canada through a Discovery Grant (RGPIN-2025-04460). This research was undertaken, in part, thanks to funding from the Canada Research Chairs Program (CRC-2024-00164). We used infrastructure funded by the Canada Foundation for Innovation (John R. Evans Leaders Fund, project 45547) and the British Columbia Knowledge Development Fund, with additional computing resources provided by the Digital Research Alliance of Canada.

## Author contributions

L.T. and X.T. conceived the project and designed the MicroWorld framework. L.T. developed the model architecture, implemented the 2D and 3D training and evaluation pipelines and performed the experiments and latent-space analyses. W.S. and Y.W. contributed to dataset curation, baseline benchmarking and visualization. X.T. supervised the study and acquired funding. L.T. and X.T. wrote the manuscript with input from all authors, and all authors reviewed and approved the final version.

---

**Extended Data Figure 1.**
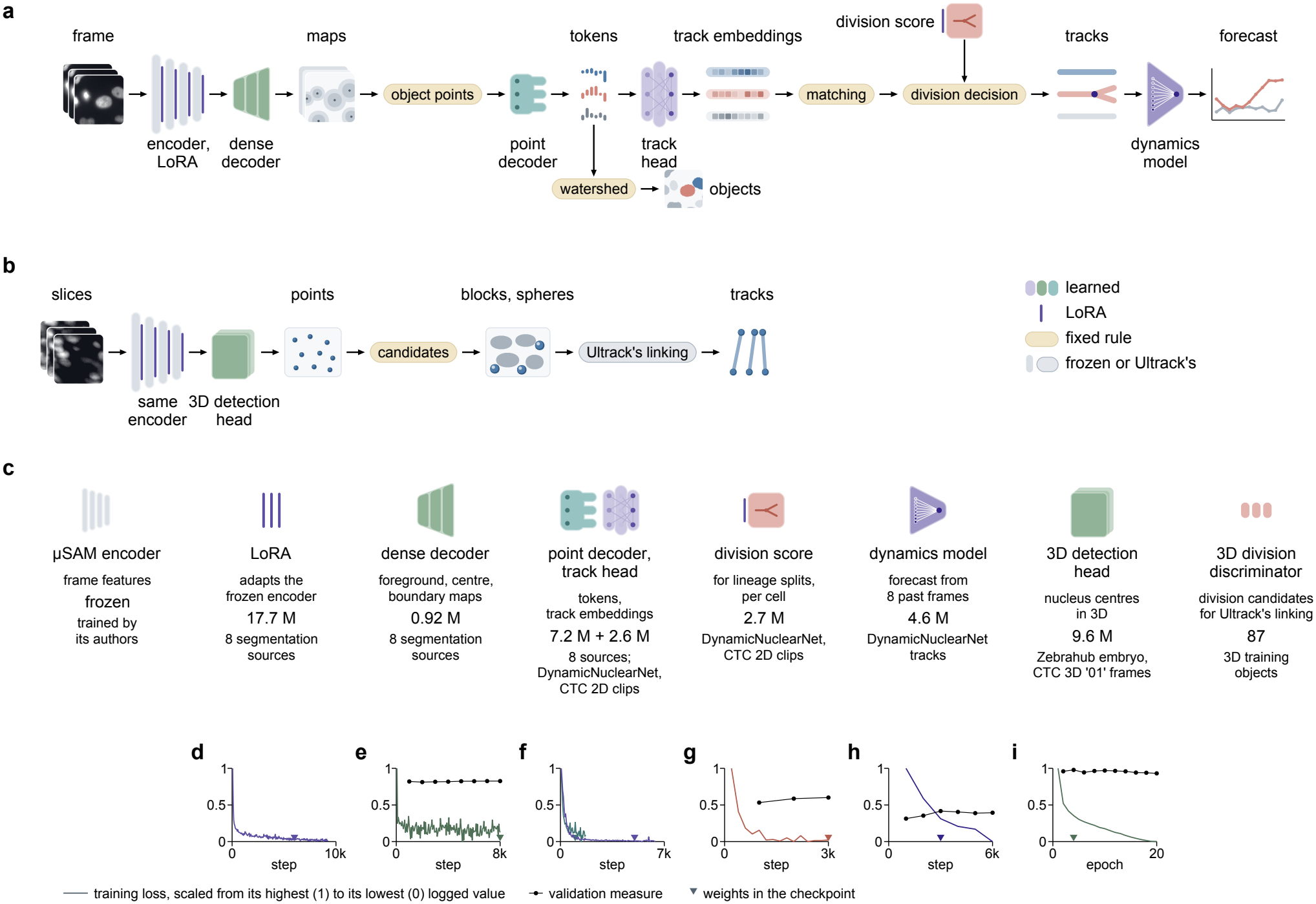
| The unified MicroWorld architecture in full: 2D and 3D pipelines, model components and training curves. Tinted blocks denote learned modules (indigo strips, low-rank adapters, LoRA), cream pills mark fixed rules, grey elements represent frozen or Ultrack components and arrows trace data flow. **a**, The 2D pipeline illustrated on the DynamicNuclearNet validation movie from Fig. 1, running from the encoder to the 4-frame division forecast (dividing nucleus from Fig. 1 in red and non-dividing nucleus in grey). The division score that assigns lineage splits is supplied by a dedicated LoRA branch or by the track head, whereas the forecast anticipates division within 4 frames. **b**, The 3D pipeline: the same adapted encoder processes each *z* slice (Zebrahub validation sample), followed schematically by 3D detection points, candidate objects (Ultrack segment blocks and spheres) and Ultrack linking. **c**, The eight model components and trainable parameter counts: frozen µSAM encoder, LoRA with the initial dense decoder (17.7 M), dense decoder (0.92 M), point decoder with track head (7.2 M and 2.6 M), division score (2.7 M), dynamics model (4.6 M), 3D detection head (9.6 M) and 3D division discriminator (87). Cards list ‘8 segmentation sources’ (the eight segmentation datasets) and the Zebrahub training embryo. **d**–**i**, Training curves for the corresponding components in **c**. Curves show training loss scaled from its maximum (1) to minimum (0) logged value. Black dots denote validation metrics in their native units (**e**, mSA on 50 DynamicNuclearNet validation images, **g**,**h**, AUPRC on held-out training or validation movies, and **i**, node recall on the 14 Zebrahub validation samples), and triangles mark the selected training step or epoch.

**Extended Data Figure 2.**
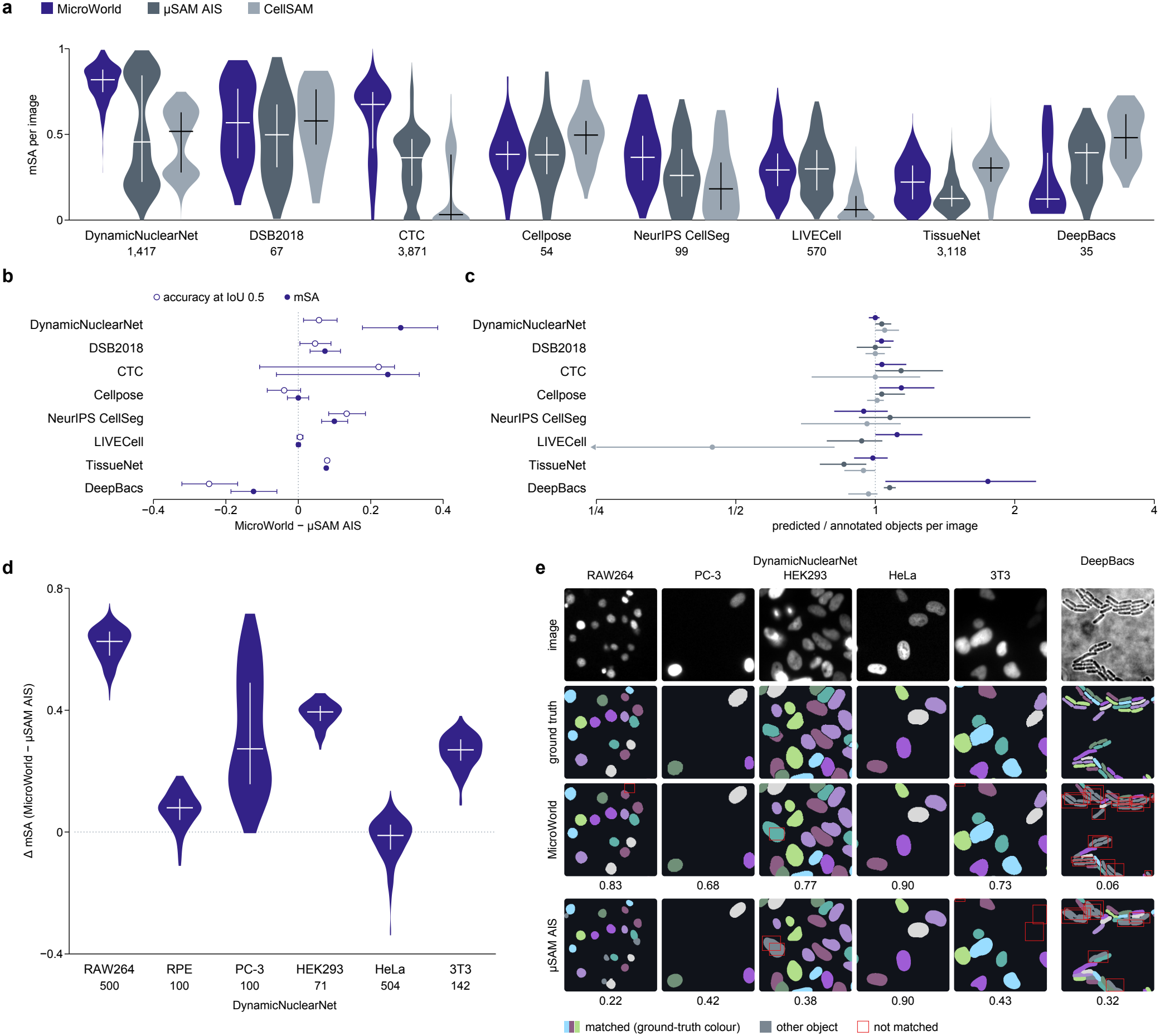
| MicroWorld’s segmentation gain over µSAM AIS on the same encoder arises mainly from mask outlines on DynamicNuclearNet. Images match Fig. 2a: validation splits for six datasets, Cell Tracking Challenge (CTC) 2D ‘02’ frames and the DeepBacs test set. **a**, Per-image mSA distributions for MicroWorld, µSAM AIS and CellSAM across the eight datasets (image counts below the axis): violins show kernel density across images, horizontal bars medians and vertical bars interquartile ranges. **b**, Mean paired difference (MicroWorld minus µSAM AIS) with 95% bootstrap CIs (**Methods**): open dots show accuracy at IoU 0.5 (object detection) and filled dots show mSA (detection and boundary accuracy). MicroWorld leads on DynamicNuclearNet (+0.057 at IoU 0.5 and +0.283 in mSA) and NeurIPS CellSeg (+0.134 and +0.100, largely from detection), whereas it trails on DeepBacs (*−*0.246 and *−*0.124). **c**, Ratio of predicted to annotated masks per image (*n*_pred_*/n*_gt_, log scale), excluding images with *≥* 300 annotated objects: dots show medians and lines interquartile ranges. MicroWorld’s median ratio is 1.00 on DynamicNuclearNet and 1.75 on DeepBacs, where it predicts more objects than are annotated. **d**, Per-image mSA difference on DynamicNuclearNet stratified by cell line, plotted as in **a**: gains peak in RAW264 (median +0.63). **e**, Representative DynamicNuclearNet validation images (five cell lines) and one DeepBacs test image, selected among candidate images as the one nearest each group’s median difference (**Methods**), with per-image mSA below. Coloured objects match ground truth at IoU *>* 0.5 (ground-truth colour), grey objects are unmatched predictions and red boxes denote missed ground-truth objects. Across DynamicNuclearNet, both models detect similar nuclei and differ mainly in mask contours.

**Extended Data Figure 3.**
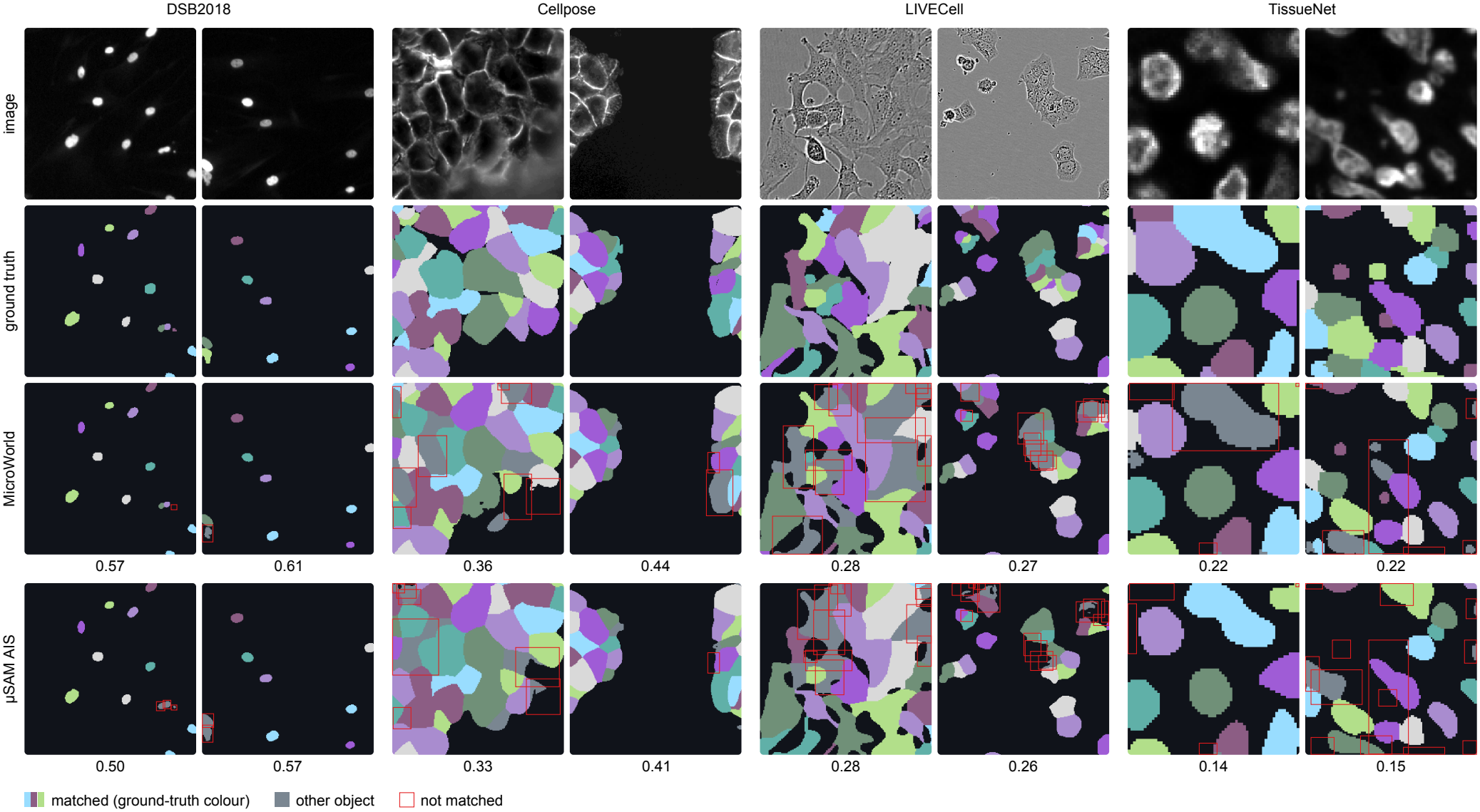
| MicroWorld matches or exceeds µSAM AIS in full-image mSA on median-case validation images across DSB2018, Cellpose, LIVECell and TissueNet. Two validation images are shown per dataset, selected near each dataset’s median mSA difference between MicroWorld and µSAM AIS (**Methods**), completing the eight-dataset comparisons alongside Fig. 2b and **Extended Data** Fig. 2e. As in **Extended Data** Fig. 2e, MicroWorld is compared with µSAM AIS, which shares the same frozen encoder. Rows display the raw image, ground truth, MicroWorld and µSAM AIS on identical fields, with full-image mSA printed below each prediction. Displayed fields are square windows of width 256, 256, 192, 256, 192, 256, 64 and 104 pixels (left to right). When a window crops a subregion of a larger image, local appearance may differ from the full-image mSA. Coloured objects match ground truth at IoU *>* 0.5 (ground-truth colour), grey objects denote unmatched predictions and red boxes mark missed ground-truth objects.

**Extended Data Figure 4.**
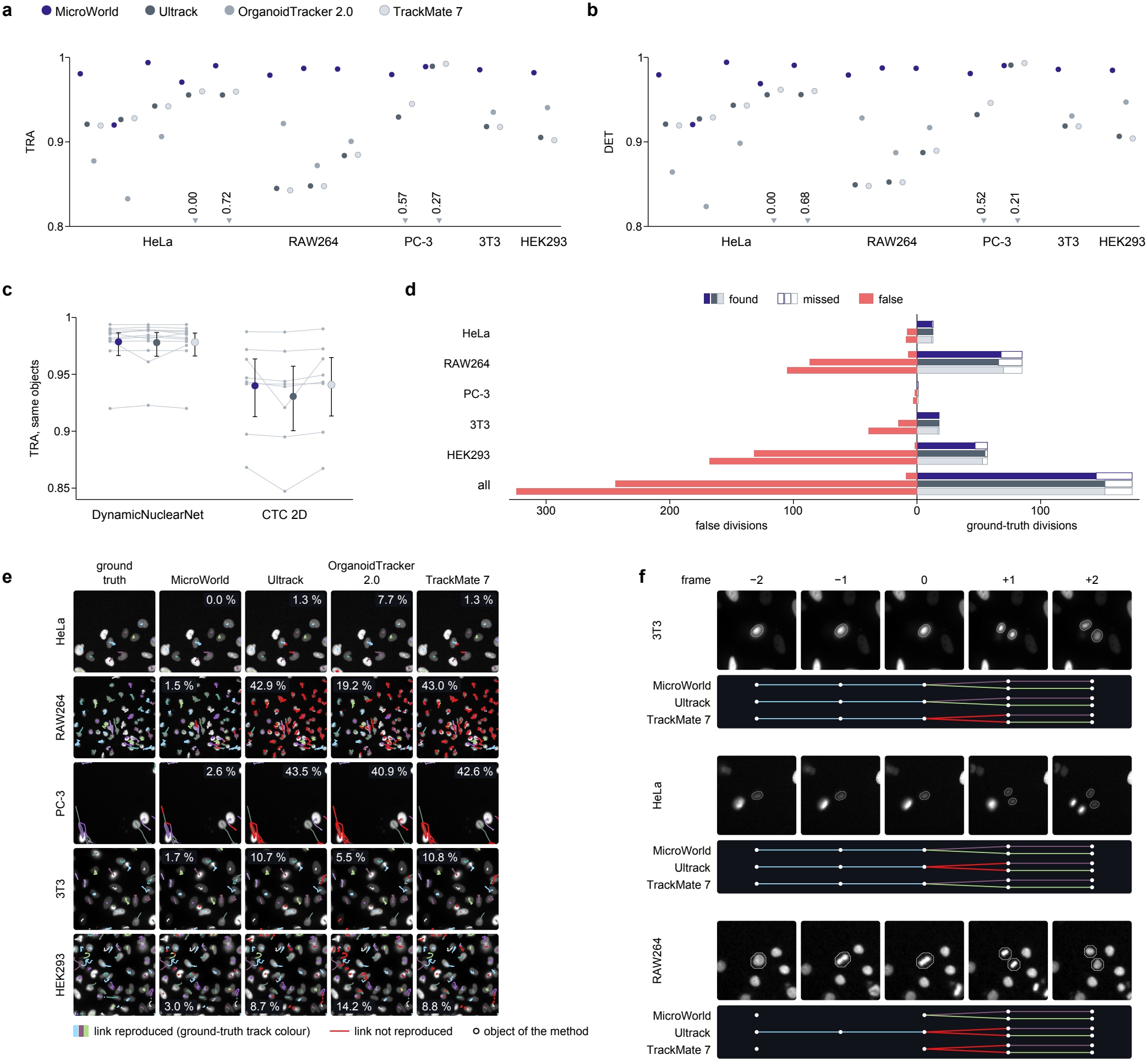
| Accurate tracks follow from MicroWorld’s masks: on identical masks, all three trackers reach comparable TRA, but MicroWorld makes far fewer false division calls. Compared trackers and colours follow Fig. 3. **a**,**b**, Per-movie TRA (**a**) and detection accuracy (DET, **b**) across the 12 DynamicNuclearNet test movies by cell line (one dot per method and movie, with triangles marking values below the axis range). MicroWorld achieves the highest TRA and DET on 10 of 12 movies. **c**, TRA when Ultrack and TrackMate 7 link MicroWorld’s masks (‘same objects’) across the 12 DynamicNuclearNet test movies and 8 CTC 2D ‘02’ test sequences: grey markers denote individual movies or sequences, and dots with whiskers show means and 95% bootstrap CIs (**Methods**). On DynamicNuclearNet, all three trackers differ by *<* 0.001. On CTC 2D, MicroWorld exceeds Ultrack by +0.0094 (95% CI 0.0016–0.0197) and trails TrackMate 7 by 0.0009 (95% CI 0.00005–0.0017). **d**, Division calls (BC(1)) on identical masks in DynamicNuclearNet test movies. Right bars show ground-truth divisions found (filled) and missed (open), and left bars show false divisions (MicroWorld, Ultrack and TrackMate 7 from top). Pooled totals (found / false / missed) are MicroWorld 145 / 9 / 29, Ultrack 152 / 244 / 22 and TrackMate 7 152 / 324 / 22. **e**, Validation movie per cell line at MicroWorld’s median margin in missed links over the strongest baseline tracker (**Methods**), formatted as in Fig. 3b (missed links in red, with their percentage shown). **f**, Three validation divisions detected by MicroWorld across frames *−*2 to +2 (0, mother’s last frame), formatted as in Fig. 3c: ground-truth outlines above and predicted lineages below (white dots show masks, track-coloured links match, red links break and blanks mark missing detections).

**Extended Data Figure 5.**
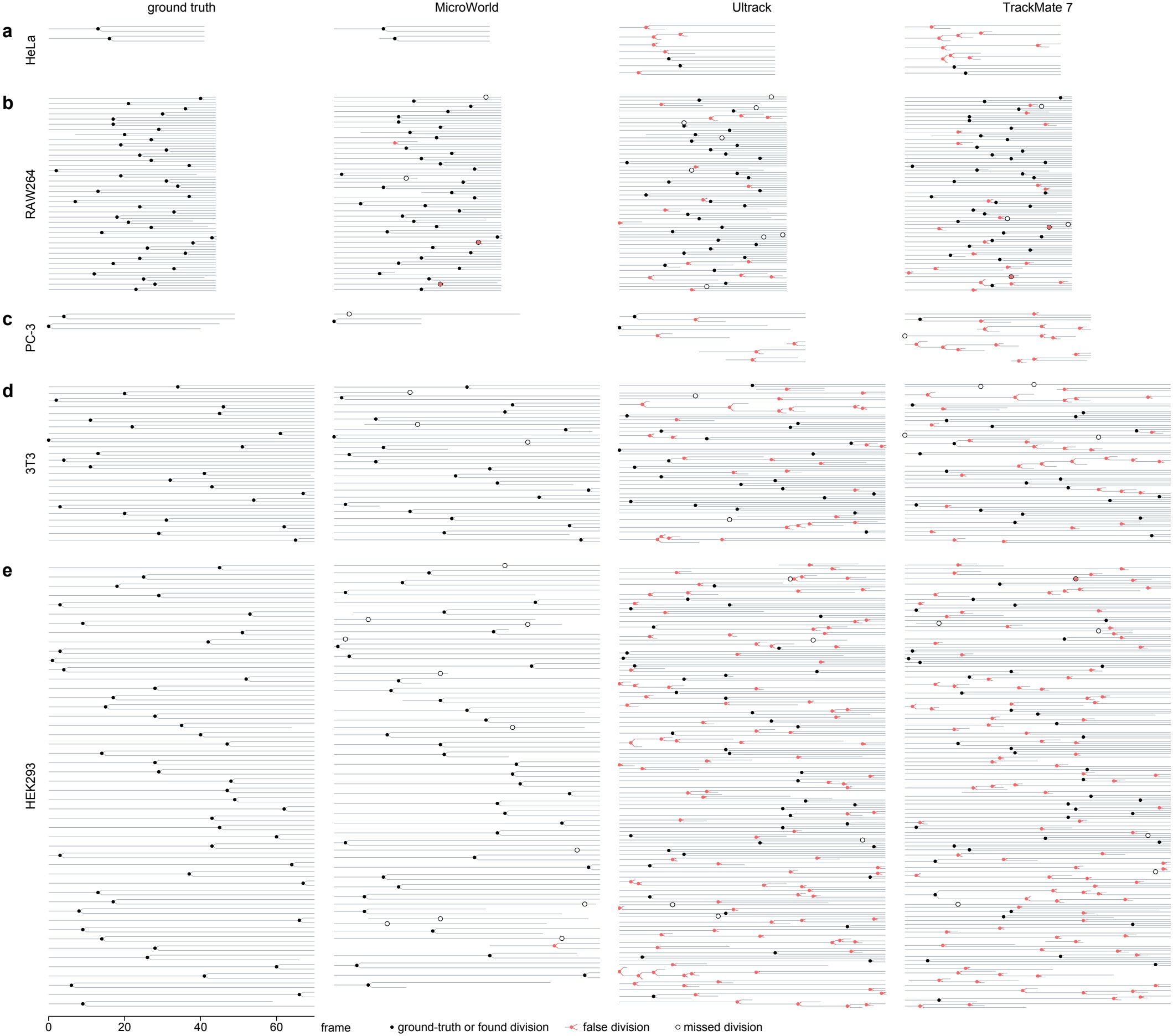
| MicroWorld makes far fewer false division calls than Ultrack and TrackMate 7 on identical masks across five validation movies. **a**–**e**, Lineages containing a ground-truth or predicted division across the five DynamicNuclearNet validation movies of **Extended Data** Fig. 4e: HeLa (**a**), RAW264 (**b**), PC-3 (**c**), 3T3 (**d**) and HEK293 (**e**). Ground truth is compared against MicroWorld, and against Ultrack and TrackMate 7 linking MicroWorld’s masks (as in **Extended Data** Fig. 4d). Grey lines trace scored tracks from first to last frame (predicted tracks interrupted by a gap count as two separate tracks), and forks connect mothers to daughters. Black dots mark ground-truth divisions or correctly matched calls under BC(1) (mother and daughters matched within one frame), red dots mark false calls and open circles mark missed divisions. A red dot inside an open circle marks a call on the right track and frame with unmatched daughters, counted as both false and missed. Pooled totals (found / false / missed of 114 ground-truth divisions) are MicroWorld 95 / 4 / 19, Ultrack 99 / 160 / 15 and TrackMate 7 98 / 176 / 16.

**Extended Data Figure 6.**
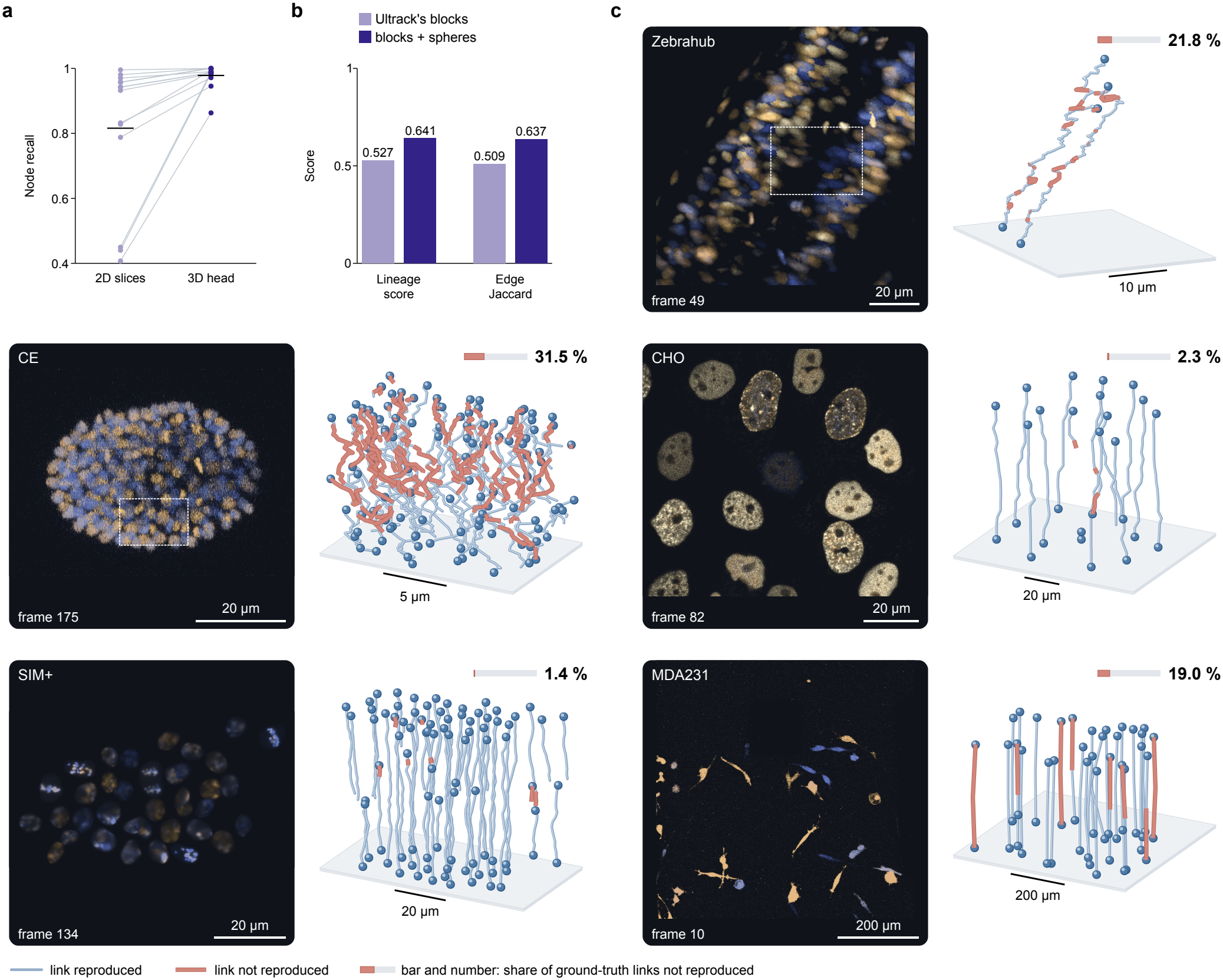
| On Zebrahub validation samples, the 3D detection head improves nuclear recall over slice-wise 2D detection, and added spheres raise tracking accuracy. **a**, Node recall (**Methods**) comparing the 3D detection head against slice-wise application of the frozen 2D model (masks merged across *z*) across the 14 Zebrahub validation samples (2,883 annotated nuclei). Horizontal ticks indicate means (0.978 with the 3D head versus 0.816 without). The paired difference is +0.162 (95% bootstrap CI 0.073–0.275, **Methods**), with the 3D head leading on all 14 samples. **b**, Pooled Zebrahub lineage score and edge Jaccard across the same 14 samples, comparing Ultrack segment blocks containing a detection (‘Ultrack’s blocks’, left) against those blocks plus predicted-diameter spheres at outside detections (‘blocks + spheres’, right). Adding spheres raised the lineage score from 0.527 to 0.641 (paired difference +0.114, 95% CI 0.014–0.251) and edge Jaccard from 0.509 to 0.637 (+0.128, 95% CI 0.024–0.262), with CIs resampled over the 8 overlapping spatiotemporal groups (**Methods**). **c**, Validation tracking examples formatted as in Fig. 4b: the Zebrahub sample at the median share of missed links (**Methods**) and the single ‘01’ validation segment from four Cell Tracking Challenge 3D datasets: Fluo-N3DH-CE, Fluo-N3DH-CHO (also shown in Fig. 4b), Fluo-N3DH-SIM+ and Fluo-C3DL-MDA231. Left panels show one depth-coded maximum-intensity projection. Right panels show ground-truth links reproduced (blue) or missed (red) by MicroWorld, with bars and percentages showing the missed share (Zebrahub 21.8%, CE 31.5% in the window shown, CHO 2.3%, SIM+ 1.4% and MDA231 19.0%). All panels show validation data.

**Extended Data Figure 7.**
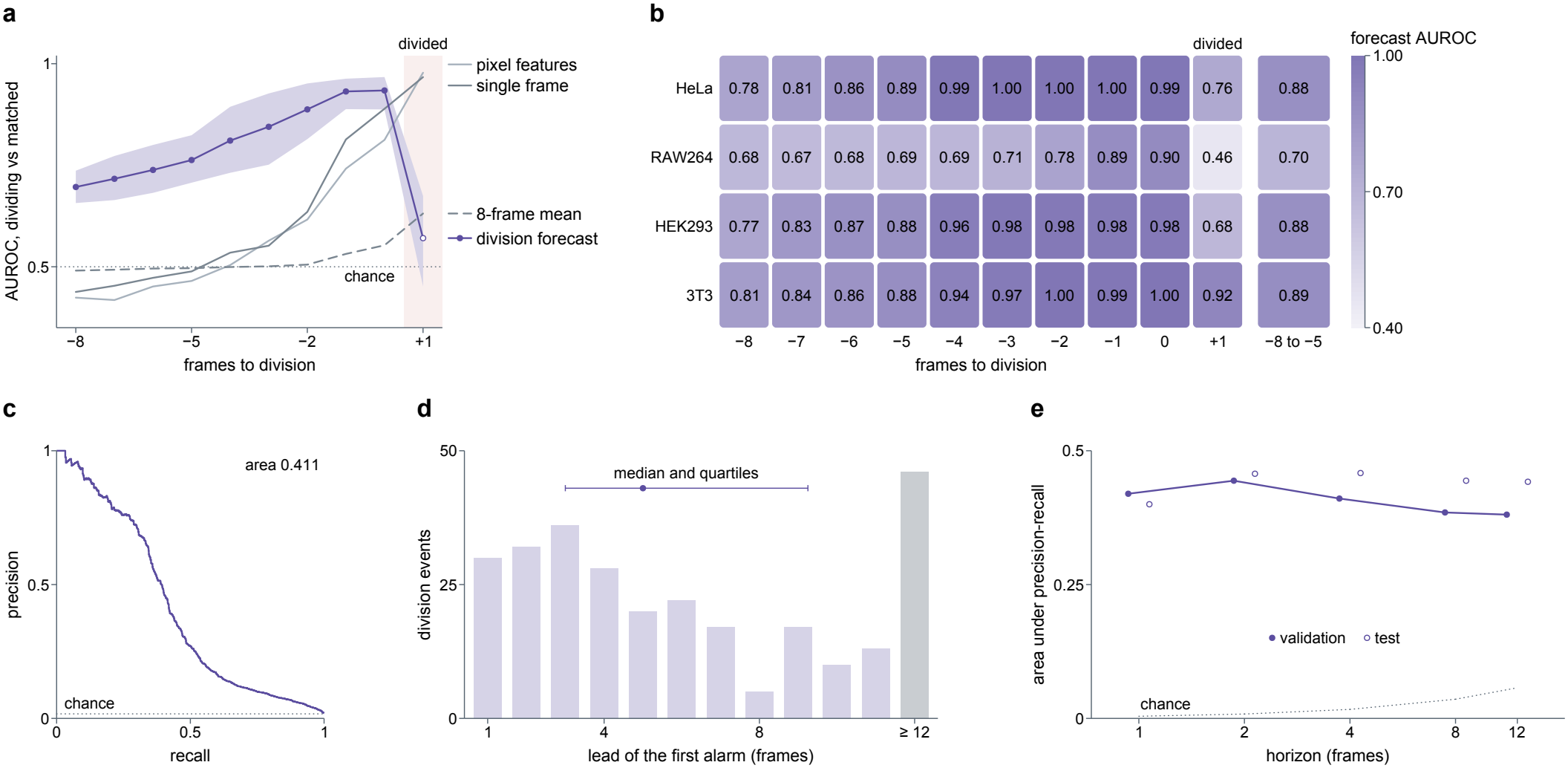
| The division forecast separates dividing nuclei from matched controls up to eight frames ahead and alarms most divisions. **a**, Pooled per-frame AUROC distinguishing dividing mothers from matched controls (**Methods**) across four cell lines from frames *−*8 to +1 (0 denotes the mother’s last frame and +1 the mean over both daughters). Indigo shows the division forecast with its 95% bootstrap CI band (filled dots, CI above 0.5). Grey curves show three linear read-outs fitted to rule-based early-mitosis labels (**Methods**): single-frame token, 8-frame mean token and four annotated-mask features (‘pixel features’). AUROC at frames *−*8 and 0 is 0.696 (95% CI 0.657–0.737) and 0.934 for the forecast versus 0.438 and 0.889 for the single-frame read-out. **b**, Per-line and per-frame forecast AUROC point estimates (HeLa 29, RAW264 159, HEK293 40 and 3T3 20 divisions) plus the AUROC of each nucleus’s mean forecast over frames *−*8 to *−*5 (right column, pooled 0.748, 95% CI 0.70–0.81). AUROC is at least 0.669 at every frame from *−*8 to 0 in every line. **c**, Precision–recall curve for 4-frame division over 69,514 cell-frames in 18 validation movies (1,175 positives): AUPRC is 0.411 versus 0.017 by chance (dotted line), and 0.458 on test movies. **d**, First-alarm lead times in frames (threshold 0.536, **Methods**) for the 304 validation division events, with the grey bar showing events alarmed at window start. Overall, 276 of 304 validation events (90.8%) and 91.9% of 173 test events trigger an alarm, both at a median lead of 5 frames (validation quartiles 3 and 9.25). **e**, Validation (filled) and test (open) AUPRC across horizons of 1, 2, 4, 8 and 12 frames against chance (dotted line). Panels **a**,**b** use 248 matched pairs in 18 validation movies (movie-level 95% bootstrap CIs, **Methods**), and **c**–**e** show point estimates.

**Extended Data Figure 8.**
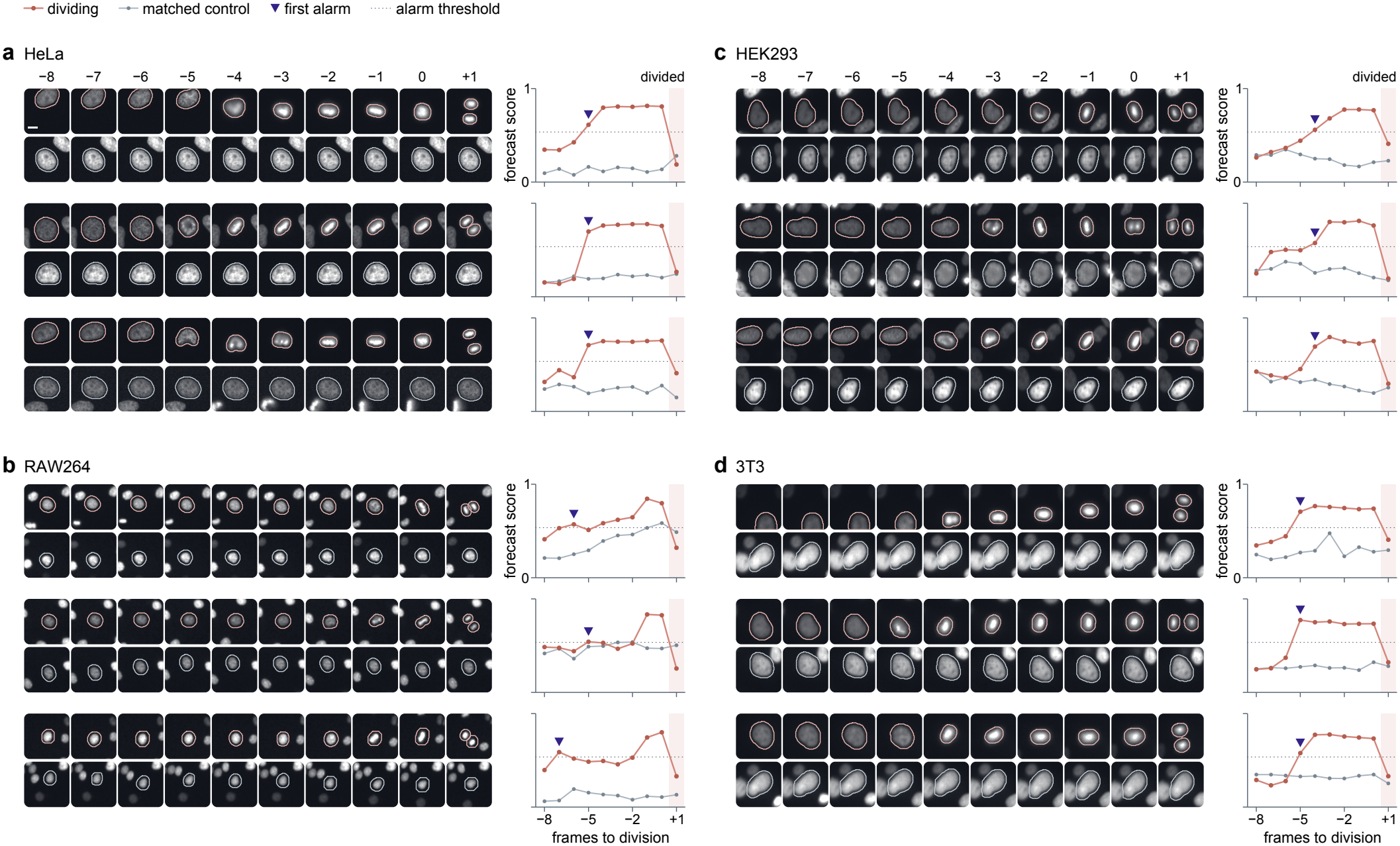
| Across representative median-lead events in four cell lines, the forecast first crosses the alarm threshold four to seven frames before division. **a**–**d**, Three DynamicNuclearNet validation division events each for HeLa (**a**), RAW264 (**b**), HEK293 (**c**) and 3T3 (**d**), selected nearest each cell line’s median first-alarm lead time (5, 6, 4 and 5 frames, respectively, **Methods**). Left, dividing nucleus (upper strip, showing both daughters at frame +1) and matched control (lower strip, **Methods**) with annotated outlines from frames *−*8 to +1 (0, mother’s last frame), in 74-pixel square crops fixed at each nucleus’s frame-0 position. Right, division forecast traces for each pair (dividing nucleus in red and matched control in grey, with frame +1 plotting the mean across both daughters). Dotted lines denote the alarm threshold and triangles mark the first alarm. Controls stay below threshold in 10 of 12 pairs. Scale bar in **a**, 10 µm.

**Extended Data Figure 9.**
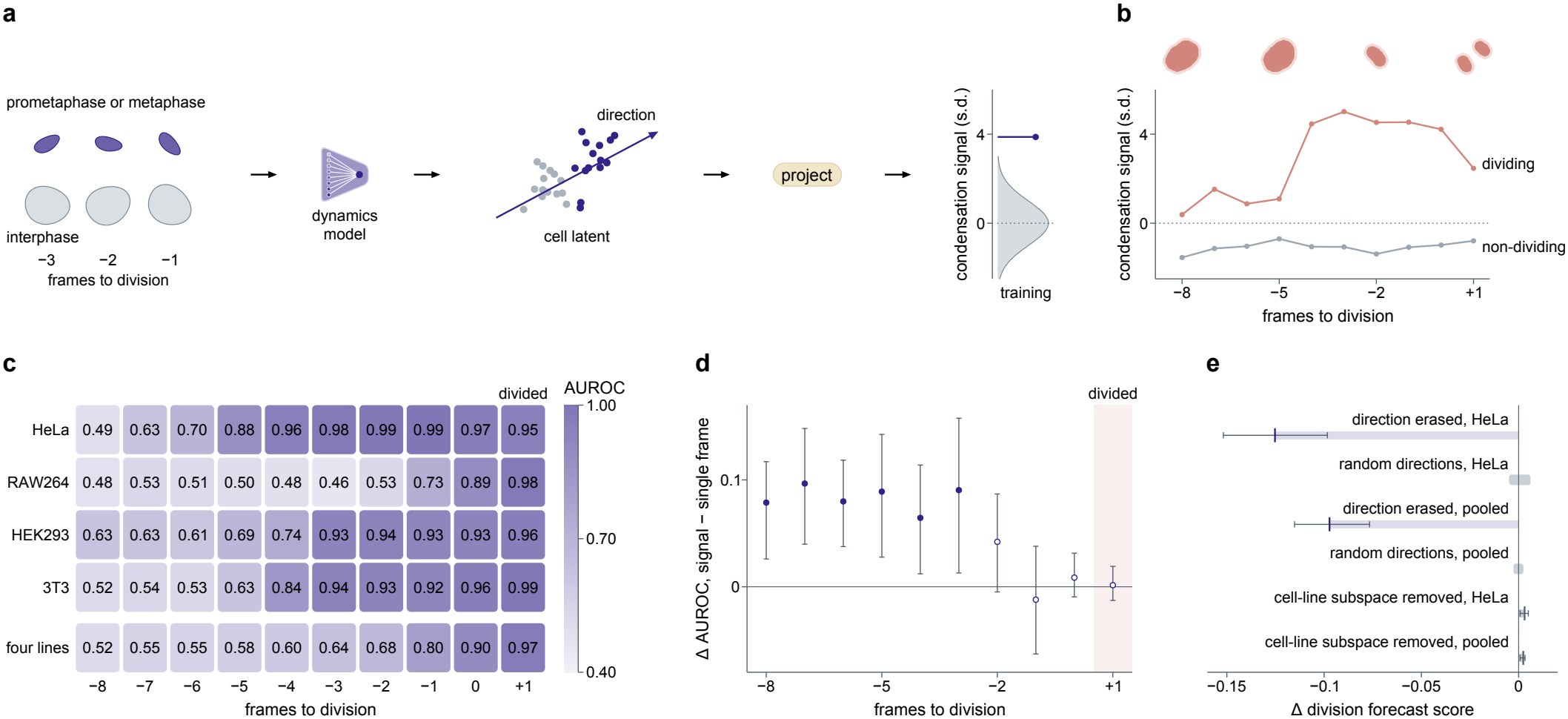
| Part of the forecast relies on a condensation signal in the cell latent, and erasing it lowers the forecast score. **a**, Construction of the condensation signal: rule-based early-mitosis labels (**Methods**) classify dividing nuclei in DynamicNuclearNet training movies 1–3 frames before division as prometaphase or metaphase (indigo) versus interphase (grey, schematic pictograms). A linear direction fitted on the cell latents separates the two classes (3,305 training cell-frames, 1,080 prometaphase/metaphase), and projection onto this axis, standardized in s.d. of the 435,863 interphase training cell-frames, defines the condensation signal. **b**, Condensation signal from frames *−*8 to +1 for the example pair in Fig. 5a (dividing nucleus in red and matched control in grey, **Methods**). **c**, Point-estimate AUROC of the condensation signal against matched controls by cell line and pooled across all four lines. At frame 0: HeLa 0.968, RAW264 0.891, HEK293 0.931 and 3T3 0.960. **d**, Paired difference in pooled AUROC (condensation signal minus single-frame token read-out) with 95% bootstrap CIs: filled dots indicate CIs above zero (frames *−*8 to *−*3). At frames *−*8 to *−*3, the signal exceeds the read-out by 0.065–0.097 (at *−*8 and *−*7 because the read-out falls below chance). **e**, Change in division forecast score after erasing the condensation direction on validation cell-frames labelled prometaphase or metaphase 1–3 frames before division (HeLa: 90 cell-frames in 7 movies, pooled: 232 cell-frames in 16 movies). Erasure lowered mean scores by 17%, from 0.738 to 0.613 (*−*0.125, 95% CI *−*0.152 to *−*0.098), in HeLa and by 14%, from 0.717 to 0.620 (*−*0.097, *−*0.115 to *−*0.077), overall. Grey bands span the 2.5th–97.5th percentiles across 200 random directions from the same state covariance. Removing the four-dimensional cell-line read-out subspace (**Methods**) alters scores by +0.003 (HeLa) and +0.002 (pooled). Panels **c**,**d** use 248 pairs across 18 movies (**d**, 95% CIs, **Methods**).

**Extended Data Figure 10.**
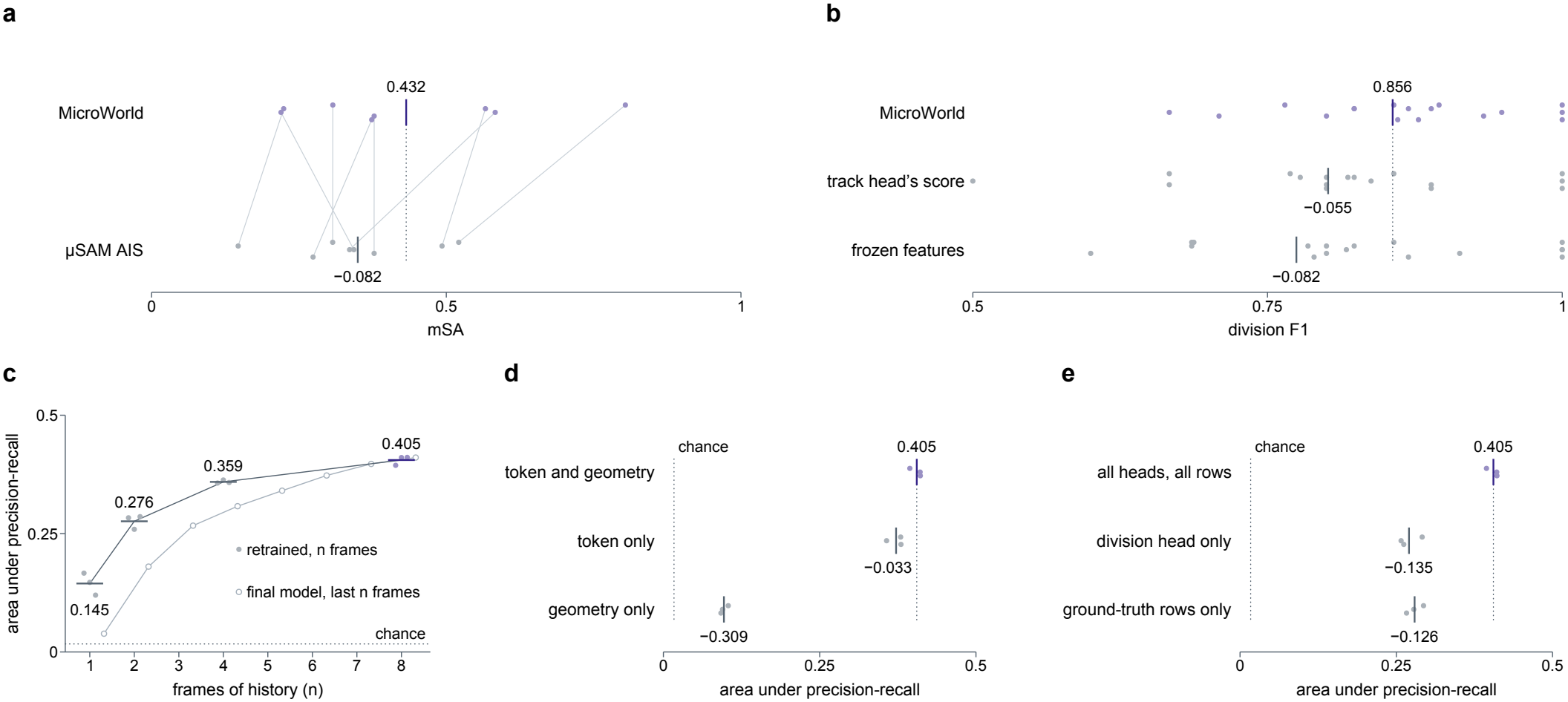
| Ablation studies confirm that each tested component contributes to segmentation, division calling or forecasting. The 3D detection head is ablated in **Extended Data** Fig. 6a. **a**, Paired comparison of mSA between MicroWorld (indigo) and µSAM AIS (grey) across the eight datasets of Fig. 2a (paired dots and vertical ticks for means): 0.432 (95% CI 0.404–0.455) versus 0.350 (0.329–0.382), giving a paired gain of +0.082 (0.042–0.102, 95% bootstrap CIs, **Methods**). **b**, Validation division F1 comparing three division-score sources within the same tracker: MicroWorld’s dedicated LoRA branch, the track head’s built-in score (‘track head’s score’) and the branch’s head on frozen features without encoder adapters (‘frozen features’). Dots show the 17 validation movies containing divisions and ticks show pooled F1 across all 18 DynamicNuclearNet validation movies: 0.856, 0.801 and 0.775. MicroWorld exceeds frozen features by +0.082 (95% CI 0.034–0.124), while frozen features trail the track head’s score by 0.027 (0.001–0.048, **Methods**), confirming that adapting the encoder drives the branch’s gain. **c**, Forecast AUPRC as a function of history length *n ∈ {*1, 2, 4, 8*}* frames, comparing retrained models (dots for three seeds, ticks for means: 0.145, 0.276, 0.359 and 0.405) against the final model restricted to its last *n* frames (open circles), with the dotted line marking chance (0.017). **d**, Forecast AUPRC when retraining with both cell tokens and geometry (reference 0.405), tokens only (0.372) or geometry only (0.097). **e**, Forecast AUPRC when retraining with all heads and all training samples (‘all heads, all rows’, reference 0.405), the division head alone (‘division head only’, 0.270) or the 451,997 ground-truth-linked samples alone (‘ground-truth rows only’, 0.279). Panels **c**–**e** vary one factor per arm across seeds 0–2 (**Methods**) on the 18 validation movies.

